# SnoRNAs guide mRNA-specific translation via the multisynthetase complex

**DOI:** 10.64898/2026.12.04.771299

**Authors:** Maximilian Felix Blank, Christian Rohde, Daniel Heid, Viral Shah, Marina Scheller, Sarah Miriam Naomi Zimmermann, Catana Allert, Cornelius Pauli, Azmal Ali Syed, Laura Werner, Fengbiao Zhou, Sandra Förmer, Yi Liu, Dennis Gerloff, Junyan Lu, Michaela Frye, Matthias W. Hentze, Jeroen Krijgsveld, Carsten Müller-Tidow

## Abstract

Small nucleolar RNAs (snoRNAs) are abundant non-coding RNAs that guide ribosomal RNA modifications during ribosome biogenesis. Beyond this canonical role, snoRNAs are increasingly implicated in cellular homeostasis and human disease, yet how dysregulated snoRNAs drive pathology remains poorly understood. Here, we identify a previously unrecognized function of C/D box snoRNAs in gene-specific translational control. Using SNORD81 as a paradigm, we show that individual snoRNAs bind directly to the multisynthetase complex (MSC) and, through sequence complementarity, recruit specific target mRNAs to it. This interaction promotes efficient translation of selected transcripts, including SNORD81-guided CPNE3 mRNA, without affecting mRNA abundance. Transcriptome-wide mapping revealed thousands of MSC-associated snoRNA–mRNA interactions, suggesting that snoRNA-guided recruitment of mRNAs to the MSC represents a widespread regulatory mechanism. Functionally, this pathway governs leukemic stem cell properties in acute myeloid leukemia. These findings uncover a new mechanism of translational regulation, position snoRNAs as regulators of selective mRNA translation, and identify a previously unrecognized pathway contributing to leukemogenesis.

## Main

SnoRNAs are non-coding RNAs (ncRNAs) ranging from 60 to 300 nucleotides, the vast majority of which are encoded within introns of pre-mRNAs. SnoRNAs can be divided into two major groups: C/D box snoRNAs form snoRNP complexes with four core proteins (fibrillarin, Nop56, Nop58, and 15.5-kDa/Snu13), thereby mediating 2’-O-methylation of pre-rRNA in a sequence-complementary manner. H/ACA box snoRNAs, on the other hand, associate with dyskerin, Gar1, Nhp2 and Nop10, and facilitate pseudouridylation of the ribosomal precursor RNA.

A steadily increasing number of studies has shed light on the pathogenetic relevance of snoRNAs in a variety of cancer entities^1^. In acute myeloid leukemia (AML), our group has previously shown that depletion of a single C/D box snoRNA can inhibit proliferation of AML cells and that dynamic 2’-O-methylation at specific rRNA sites can redirect the translational program and promote leukemic stem cell (LSC) self-renewal^2,3^. SnoRNA/RNP formation and function are thus emerging as important mechanisms in leukemogenesis and maintenance of acute myeloid leukemia.

Recent evidence suggests that snoRNAs may exert functions beyond ribosomal RNA modification, but the mechanisms by which they regulate gene expression remain largely unknown. Reported non-canonical functions include the binding and methylation of mRNA or tRNA, which in turn affect stability, splicing, function or translation of the target RNA^4–7^. It has also been shown that some snoRNAs can bind to specific mRNAs and 7SL RNA, thereby guiding the signal recognition particle (SRP) to the translation machinery and enhancing translocation of newly synthesized proteins to the endoplasmic reticulum^8^.

Aminoacyl-tRNA synthetases (ARSs) transfer amino acids to their corresponding tRNAs, thus providing the substrates for translation and protein synthesis. In eukaryotes, each of the 20 amino acids encoded by the genetic code has its own cognate cytosolic ARS. The eukaryotic cytosolic ARSs can be divided into two groups, based on whether they remain free or associate with other ARSs and auxiliary proteins to form the multisynthetase complex (MSC)^9^. The mammalian MSC is composed of nine ARSs and three non-enzyme components (ARS-interacting multifunctional proteins (AIMPs) 1–3). Besides their role in generating aminoacyl-tRNAs, several MSC components have been implicated in diverse cellular processes, such as cell cycle regulation, angiogenesis and inflammatory, apoptotic or DNA damage response^10^. Several of the different MSC components have individually been linked to functions in tumorigenesis^11^. However, those implications often rely on the respective component leaving the multiprotein complex and exerting a function by its own. A broader role for the multisynthetase complex (MSC) in translation and protein synthesis, beyond supplying charged tRNAs, has been suggested ^12,13^. However, a recent study proposed that the primary function of the MSC is non-translational, based on the finding that mammalian cells expressing a multisynthetase complex lacking the ARSs QARS and RARS showed little or no difference in protein synthesis rates^14^. Hence, the precise role of the MSC in translational regulation is still under debate and the underlying mechanisms remain elusive. Here, we identify a previously unrecognized mechanism in which C/D box snoRNAs guide specific mRNAs to the multisynthetase complex (MSC) to regulate their translation, ‘spoon feeding’ them limited amino acids by physical proximity to their source, and show that its dysregulation contributes to leukemogenesis.

### SNORD81 promotes leukemic stem cell properties independent of canonical rRNA methylation

Small nucleolar RNAs (snoRNAs) canonically function by guiding the rRNA methyltransferase fibrillarin (FBL) to its targets. We and others previously linked differential rRNA 2’-O-methylation with multiple phenotypes including leukemic cell proliferation and stemness^2,15^, suggesting a close association between snoRNA levels and 2’-O-methylation. We also demonstrated, however, that multiple rRNA 2’-O-methylation sites in AML were constitutively modified at nearly 100%, indicating a static state (**Supplementary Figure 1A**). We reasoned that non-canonical snoRNA functions can be identified particularly for those snoRNAs whose varying levels associate with distinct phenotypes, whereas their respective rRNA methylation target site remains static. SNORD81 emerged as particularly interesting as it ranked among the most highly expressed snoRNAs in AML (**Figure 1A**). Small RNA sequencing data of primary AML specimens with low, medium or high leukemic stem cell (LSC) frequency in vivo showed that SNORD81 expression correlated closely with AML LSC frequency (**Figure 1B**)^16^. SNORD81 expression was higher in primary AML samples compared to CD34^+^ progenitor cells from healthy donors (**Figure 1C**). Forced expression of SNORD81 in HSCs (CD34^+^) from healthy donors enhanced clonogenic potential (**Figure 1D, Supplementary Figure 1B**). This effect was even more pronounced upon replating of CFUs and SNORD81 overexpression preserved colony formation capacity. We transplanted CD34^+^ HSPCs with or without forced SNORD81 expression (GFP+) into NSG-3GS mice. SNORD81 expression resulted in an increased proportion of GFP+ human cells in peripheral blood at early time points post-transplantation, indicating enhanced short-term repopulating activity (**Figure 1E, Supplementary Figure 1C**). These findings suggested that SNORD81 dysregulation could affect leukemogenesis and potentially (leukemic) stem cell properties. However, 2’-O-methylation at the SNORD81 target site, i.e. nucleotide 391 of the 28S ribosome subunit, did not differ across primary AML specimens, samples with high or low LSC frequency, or even between differentiated WBCs and HSPCs (CD34^+^) (**Figure 1F**). SNORD81 rRNA target site methylation levels were close to 100% in all tested samples. We did not detect a correlation between SNORD81 levels and 2’-O-me at 28S-391 in 88 primary AML patient samples (**Figure 1G**). In addition, SNORD81 was not enriched in binding to fibrillarin (FBL), the methyltransferase responsible for 2’-O-methylation, as indicted by RIP sequencing of FBL (**Figure 1H**). These findings suggested that SNORD81 may contribute to AML biology and stemness through a mechanism unrelated to its canonical rRNA guide function.

**Figure 1.**
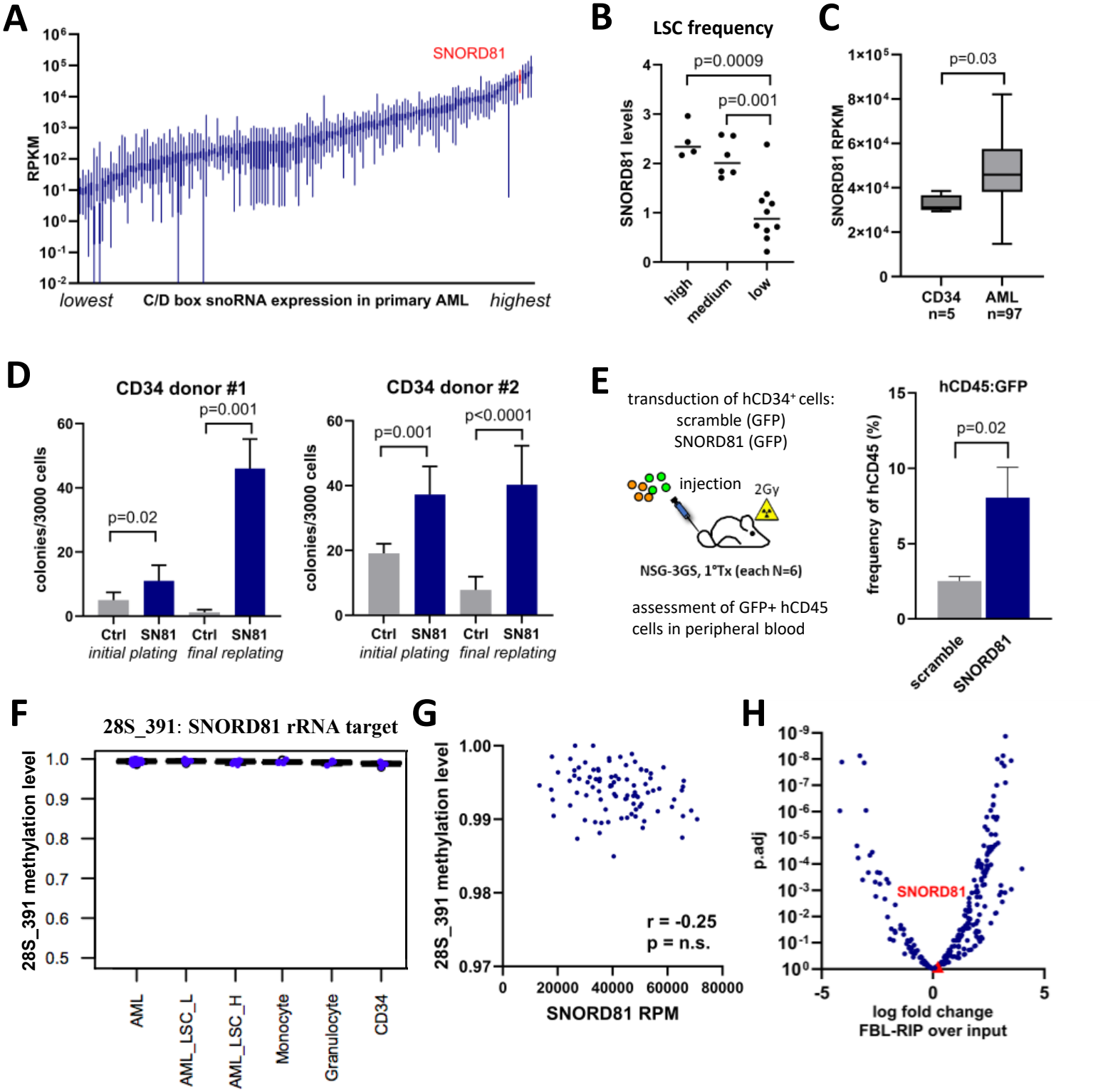
SNORD81 exerts its role in AML predominantly via a snoRNP-independent mechanism. A. Small RNA sequencing data from primary AML patient samples (n=88). Ranking of C/D box snoRNA expression levels based on their abundance in AML. RPKM are indicated with 95% confidence intervals. B. SNORD81 expression associated with leukemic stem cell (LSC) frequency in AML. LSC frequency was determined by injection of primary AML blasts into NSG mice and has been previously described^16,34^. Small RNA sequencing was performed on samples with low, medium LSC frequency. Depicted are SNORD81 levels and the median. C. Small RNA sequencing data from CD34^+^ progenitor cells from healthy individuals and primary AML samples (n=88). Depicted are SNORD81 reads. D. Colony forming unit (CFU) assays in CD34^+^ progenitor cells (HSCs, two different healthy donors, #3 see Supplementary Figure 1) with forced expression of SNORD81 or a control sequence. E. Schematic depiction (left): CD34^+^ progenitor cells with forced expression of SNORD81 or a control sequence, together with EGFP, were injected into sublethally irradiated NSG-3GS mice. Engraftment of human cells was assessed four weeks post-transplantation by flow cytometry of peripheral blood. Human hematopoietic cells were identified as hCD45^+^ events, and the fraction of transduced cells was determined based on GFP expression. Data represent the percentage of GFP+ cells within the hCD45^+^ compartment. Each data point corresponds to an individual mouse (n = 6 per group, right). F. Ribomethylation sequencing results from different AML and healthy cell populations. Indicated are the average methylation levels (C-score) of the SNORD81 target site on 28S (391). G. Depicted are SNORD81 levels (small RNA seq) and 28S-391 2’-O-methylation levels (riboMethseq) in 88 AML patient samples. H. Analysis of C/D box snoRNA binding to fibrillarin (FBL) by FBL-RIPseq in AML cells. Volcano plot depicts FBL-bound C/D box snoRNAs as log fold change and adjusted p-value over input.

### The multisynthetase complex (MSC) is a hub for SNORD81 and other C/D box snoRNAs

To investigate putative non-canonical functions of SNORD81 we performed pulldown experiments using *in vitro* transcribed and biotinylated SNORD81. SNORD81, but not the H/ACA box snoRNA SNORA103, could co-precipitate the snoRNP component FBL, as expected (**Figure 2A**). We used this approach to identify novel SNORD81 protein associations by coupling these *in vitro* pulldowns with mass spectrometry (**Figure 2B**). Aminoacyl-tRNA transferases were enriched relative to all negative controls (noRNA/beads-only, SNORA103) (**Figure 2C**). Notably, all identified ARSs were constituents of the multisynthetase complex (MSC), as opposed to free ARSs which were not identified. We confirmed the interaction of SNORD81 with the MSC by RIP experiments and the RNA binding properties of different MSC components by polynucleotide kinase (PNK) assays (**Figure 2D, Supplementary Figure 2A**). To assess whether this interaction was direct and to identify the MSC components involved, we performed eCLIP experiments targeting KARS, EPRS, LARS and DARS. As positive control for snoRNA binding we targeted the snoRNP component FBL, as negative control the snoRNA-independent RNA-methyltransferase FTSJ3 (**Figure 2E, Supplementary Figure 2B**). C/D box snoRNAs, but not H/ACA box snoRNAs, were enriched in KARS- and DARS-eCLIPs, as well as in the positive control (FBL), whereas LARS, EPRS and FTSJ3 did not detectably bind to any snoRNAs. SNORD81 was specifically enriched in the KARS-eCLIP but not DARS-eCLIP (**Figure 2F,G, Supplementary Figure 2C**). Thereby, these experiments show that SNORD81 directly interacts with the MSC, among many other C/D box snoRNAs.

**Figure 2.**
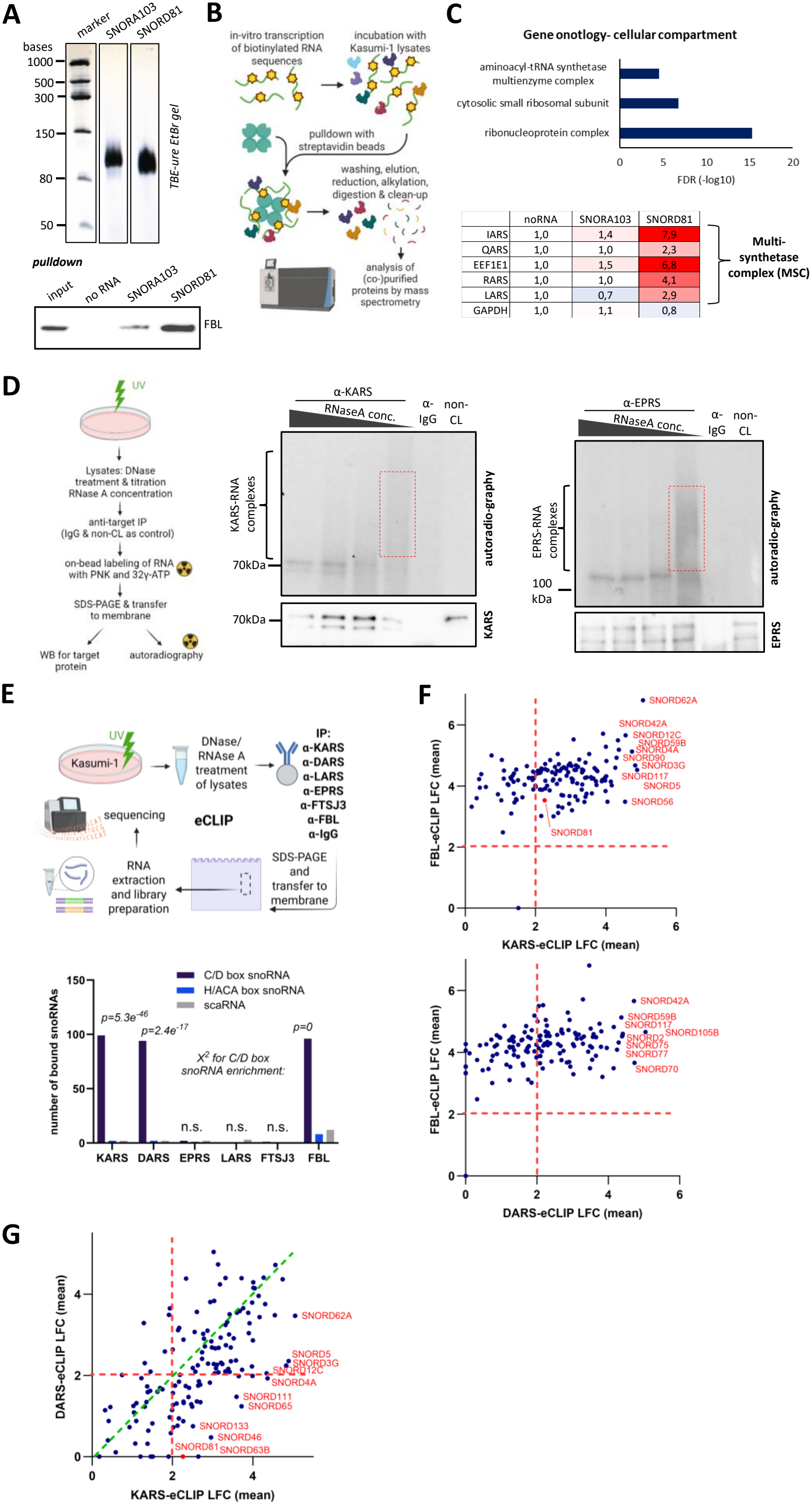
The multisynthetase complex recruits SNORD81 and multiple other C/D box snoRNAs. A. SNORD81 and the H/ACA box snoRNA SNORA103 as control were *in vitro* transcribed with biotinylated UTP and analyzed on TBE gels (upper). *In vitro* pulldown experiments were performed with Kasumi-1 lysates. Beads-only (no RNA) served as further control. Western blot for FBL served as positive pulldown control (lower). B. Schematic depiction: *in vitro* pulldowns of different *in vitro* transcribed and biotinylated snoRNAs and analysis of co-purified proteins by mass spectrometry. Created in BioRender. Rohde, C. (2027) https://BioRender.com/4js3qu6. C. Gene ontology analysis of proteins significantly enriched in SNORD81 pull-downs over both negative controls (no RNA and SNORA103). The table indicates iBAQ based enrichment scores over no RNA control for the components of the multisynthetase complex and GAPDH. D. PNK assays were performed with different RNAse concentrations and radioactive labeling of RNAs bound to EPRS and KARS. The RNAse concentration and membrane region that was excised during eCLIP experiments is highlighted in red. Equal target protein precipitation was confirmed by western blot. Scheme (left) reated in BioRender. Rohde, C. (2027) https://BioRender.com/4js3qu6. E. Schematic depiction of eCLIP experimental setup (upper): eCLIP was performed with antibodies against four MSC constituents, i.e. KARS, DARS, LARS, EPRS. Targeting of two non-MSC proteins (FBL and FTSJ3) served as control. Lower: number of bound C/D box snoRNA in each eCLIP experiment. χ2-test was performed for enrichment of C/D box snoRNAs in target-bound vs. input. Created in BioRender. Rohde, C. (2027) https://BioRender.com/4js3qu6. F. Log fold enrichment over controls (mean LFC over IgG, non-crosslinked and input) for KARS- vs. FBL-eCLIP and DARS- vs. FBL-eCLIP. Different C/D box snoRNAs and SNORD81 are highlighted. G. Log fold enrichment over controls (mean LFC over IgG, non-crosslinked and input) for KARS- vs. DARS-eCLIP. Different C/D box snoRNAs and SNORD81 are highlighted.

### Protein and RNA interaction analyses link the multisynthetase to regulation of translation

To elucidate functions of the MSC that could be regulated by SNORD81 and other snoRNAs, we performed co-immunoprecipitation experiments, using antibodies against three different MSC components, i.e. LARS, EPRS and AIMP3. The targeted MSC proteins were chosen to precipitate the entire MSC and associated proteins (**Figure 3A**) for characterization by mass spectrometry. All eleven MSC components were enriched over the IgG negative control, in each of the three co-IP experiments (**Figure 3B**). For gene ontology analysis of MSC-interacting proteins we only considered proteins that showed enrichment over IgG in all three IPs for LARS, EPRS and AIMP3 (**Figure 3C, Supplementary Figure 3**). Proteins involved in translational initiation were enriched. Several translation initiation factors such as several components of the eIF3 complex bound to MSC proteins.

**Figure 3.**
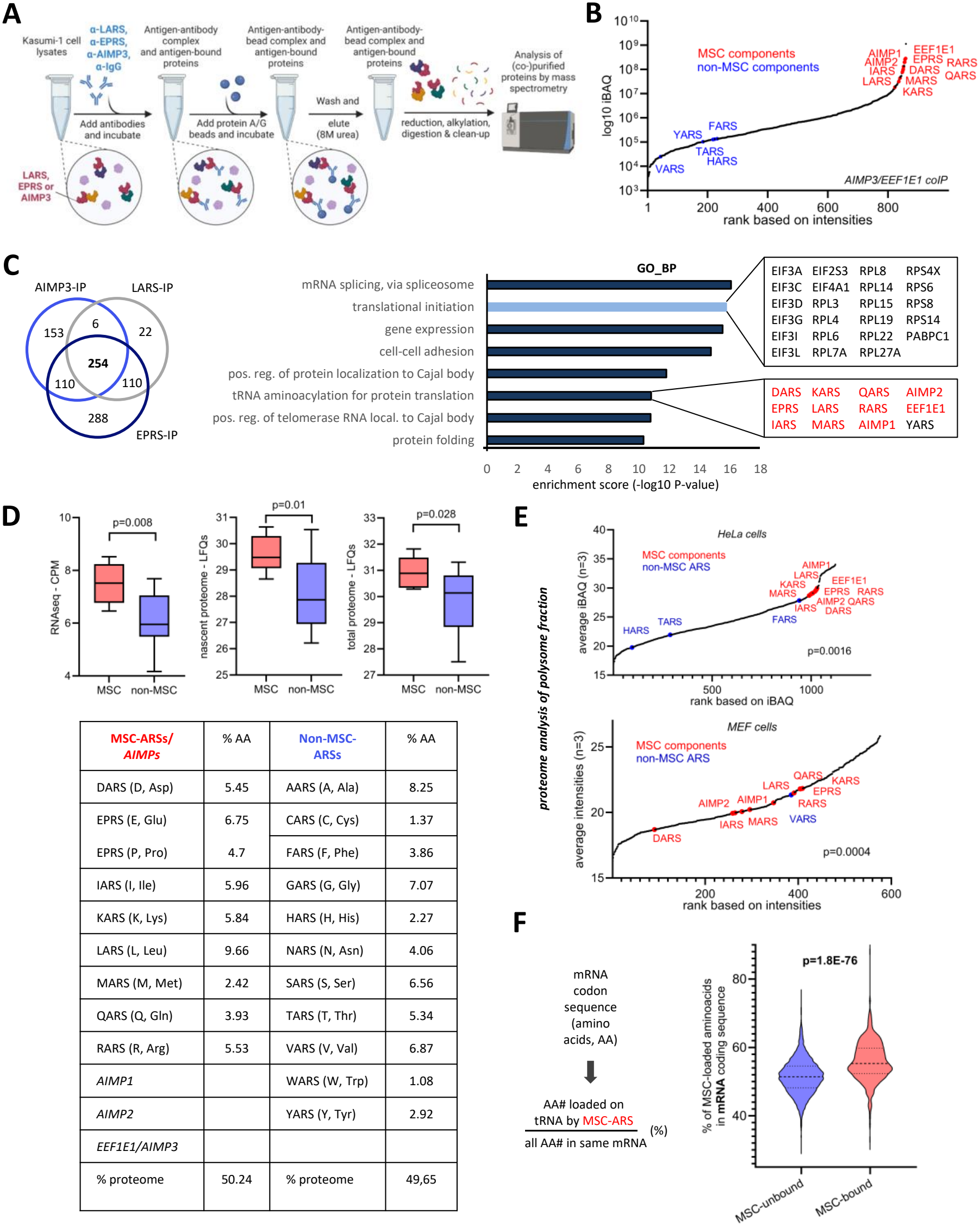
Protein and RNA interactions of the multisynthetase complex link it to translation regulation. A. MSC co-IP-MS experimental setup: MSC components were immunoprecipitated in Kasumi-1 cells with antibodies against EPRS, LARS and AIMP3 or IgG as control. Created in BioRender. Rohde, C. (2027) https://BioRender.com/4js3qu6. B. All MSC components were efficiently immunoprecipitated in all three MSC-IPs. IBAQ ranked intensities are exemplarily shown for AIMP3-IP. C. Overlap of proteins significantly enriched over IgG on the peptide level in all three IPs (left). Right: Gene ontology (GO) analysis for biological process (BP) of overlap of proteins enriched in all three IPs. Translational initiation process is highlighted and the respective proteins indicated in the table. D. MSC-ARS are overrepresented on the transcript, translational and total protein level as compared to non-MSC-ARSs. Depicted are mean read counts or LFQs, respectively, from control samples from RNAseq, nascent proteomics and total proteomics experiments (data from Figure 4A,B and Supplementary Figure 4C). The table below depicts all MSC- and non-MSC-ARSs, MSC-AIMPs are italicized. The *% AA* column indicates the relative amount that the transferred amino acid is present in the entire proteome (based on UniProtKB/Swiss-Prot data bank). Amino acids transferred by MSC-ARSs and by non-MSC-ARSs make up around 50% each in the sequences of the entire proteome. E. The MSC associates with translating ribosomes: published proteome analyses of the polysome fraction was re-analyzed for the presence of MSC components. Shown are ranked intensities (LFQ or IBAQ) of all proteins identified in the polysome fraction of HeLa (upper) ^18^ and murine embryonic fibroblasts (MEF, lower) ^17^ cells. MSC components are highlighted in red, non-MSC ARSs are highlighted in blue. MSC protein components were regularly found in polysome fractions whereas non-MSC ARSs were not. F. Amino acids whose tRNAs are loaded by the MSC are overrepresented within the coding sequence of MSC-associated mRNAs. The mRNAs enriched in MSC-eCLIP analysis (n=528) were compared to the non-enriched mRNAs with regard to the amino acid composition of the respective encoded proteins (Chi-Square test).

Amino acids transferred by MSC-ARSs and by non-MSC-ARSs make up around 50% each in the sequences of the entire proteome (**Figure 3D**). Nevertheless, we found MSC-ARS to be overrepresented on the transcript, translational and total protein level as compared to non-MSC-ARSs. Together with the observed association of the MSC with the translation machinery and the interaction of the MSC with many mRNAs observed in our MSC-eCLIP, these findings suggested an MSC function beyond the sole supply of loaded aminoacyl-tRNAs, and possibly a direct role in translation regulation.

We analyzed previously published proteome data from polysome fractionation experiments and evaluated the association of amino acyl transferases with actively translating ribosomes^17,18^. In polysome fractions from human (HeLa) and murine (MEF) cell origin almost all MSC components were regularly identified in the polysome fraction. Non-MSC amino acyl transferases were not detected to a relevant extent (**Figure 3E**). These differences suggested that specifically MSC proteins were associated with translating ribosomes in HeLa and MEF cells (p=0.0016 and p=0.0004, Chi-Square test for MSC representation).

We further characterized the mRNAs bound to the MSC as detected by eCLIP, including their codon composition. Strikingly, this revealed that mRNAs bound to the MSC were enriched in codons encoding amino acids that are loaded onto tRNAs by MSC-components (p=1.8 × 10^-76^, **Figure 3F)**. Based on these results we hypothesized that the MSC impacts translation of a specific subset of mRNAs, involving both translation initiation as well as the co-translational “local” fueling with MSC-loaded tRNAs. We further hypothesized that this regulation could be affected by MSC-bound C/D box snoRNAs.

### SNORD81 guides CPNE3 mRNA to the MSC complex

To test our hypothesis that SNORD81 guides MSC selectivity in regulating mRNA translation, we generated single cell-derived biallelic SNORD81 knockout cell lines using CRISPR/Cas9 (**Supplementary Figure 4A**). We investigated consequences of SNORD81 knockout on gene expression by nascent proteome (**Figure 4A**), total proteome (**Figure 4B**), ribosome profiling (**Figure 4C**), and transcriptome analyses (**Supplementary Figure 4B-E**). These analyses revealed that SNORD81 depletion decreased translation and reduced total protein levels of a specific set of mRNAs (**Figure 4A,B**). This set of mRNAs showed reduced ribosome binding (**Figure 4C**). Complementary RNA-Seq analyses revealed that the observed effects on translation were not explained by alterations of mRNA levels (**Supplementary Figure 4C,D)**. We selected CPNE3 mRNA as a possible MSC-SNORD81 target, as CPNE3 has been associated with tumor progression and invasive phenotypes in multiple cancers. CPNE3 translation and protein abundance was both reduced upon SNORD81 depletion, and ribosome occupancy of CPNE3 mRNA was significantly lower following SNORD81 knockout (**Figure 4A-D, Supplementary Figure 4E**). Vice versa, forced expression of SNORD81 in two different AML cell lines resulted in higher expression of CPNE3 protein without affecting its mRNA abundance (**Figure 4E**). These findings indicated that translation of CPNE3 was regulated by SNORD81 levels.

**Figure 4.**
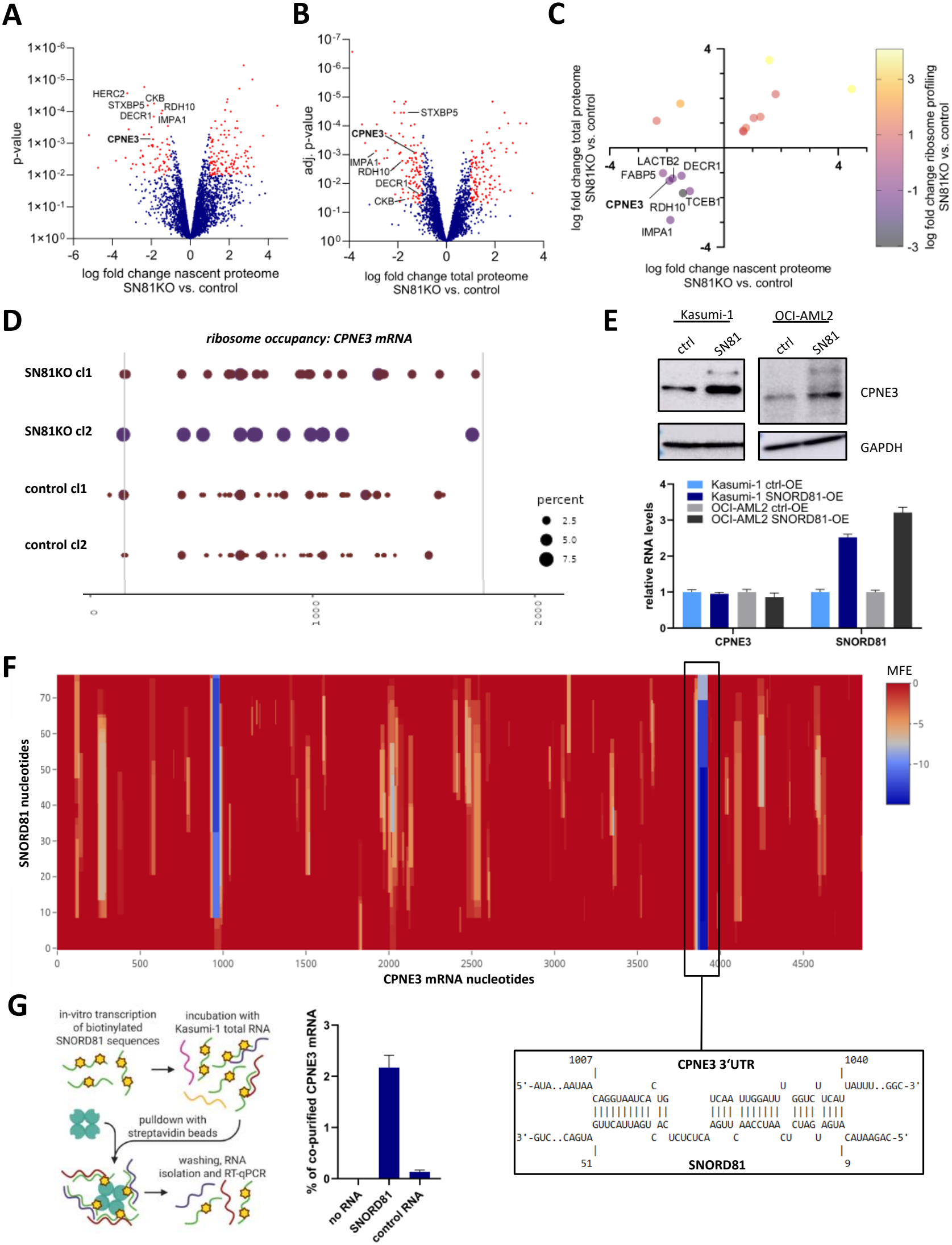
SNORD81 promotes CPNE3 translation and interacts with CPNE3 mRNA. A. The volcano plot depicts differentially translated proteins assessed by nascent proteomics in SNORD81 knockout and control cells (Kasumi-1). CPNE3 and other differentially translated proteins are highlighted. B. The volcano plot shows differentially expressed proteins assessed by total proteomics in SNORD81 knockout and control cells (Kasumi-1). The same proteins as in Figure 4A are highlighted. C. Overlap of hits significantly affected in all datasets of nascent proteome (p<0.01), total proteome (p-adj.<0.05) and ribosome profiling (p<0.05) analysis upon SNORD81 depletion. D. Read distribution on CPNE3 mRNA locus in ribosome profiling data from SNORD81 knockout and control cells. Two independent knockout clones and two control clones were analyzed. E. SNORD81 or empty vector were overexpressed by lentiviral transduction in Kasumi-1 and OCI-AML2 cells and CPNE3 levels were assessed by western blot (upper). GAPDH served as loading control. SNORD81 overexpression and unaffected CPNE3 mRNA levels were confirmed by RT-qPCR (lower). F. RNA-RNA interaction prediction by IntaRNA software^19^. RNA interaction probability based on minimum free energy (MFE). Lower: complementary sequence between SNORD81 and 3’-UTR of CPNE3 mRNA. G. A pulldown assay was performed with *in vitro* transcribed biotinylated SNORD81, which was incubated with total RNA from Kasumi-1 cells (left: scheme). After capture with streptavidin-beads, washing and RNA isolation, SNORD81-copurified RNAs were analyzed by RT-qPCR (right). Control experiments were performed with noRNA/beads-only or a control RNA of 86 bases in length. Scheme created in BioRender. Rohde, C. (2027) https://BioRender.com/4js3qu6.

To test whether CPNE3 is a target of SNORD81, we used IntaRNA^19^ and identified a complementary anti-sense interaction between nucleotides 9 and 51 of SNORD81 and nucleotides 1007 to 1040 within the 3’-UTR of CPNE3 mRNA (**Figure 4F**). To test this potential for sequence-specific RNA–RNA pairing, we performed RNA–RNA pulldown assays with *in vitro*-transcribed SNORD81, confirming its interaction with CPNE3 mRNA (**Figure 4G**).

### C/D box snoRNA interaction of KARS is mediated by a flexible N-terminal α-helix

We hypothesized that SNORD81 binds to CPNE3 mRNA, guides it to the MSC and thereby promotes its translation. A prerequisite for this model is the (direct) interaction of SNORD81 with the MSC. We generated recombinant proteins for four components of the MSC, i.e. KARS, RARS, DARS, and the N-terminus of EPRS and assessed them for SNORD81 binding in *in vitro* pulldown experiments. Consistent with our eCLIP data, only KARS showed a significant binding to SNORD81 (**Figure 5A**). Given that specific KARS binding was observed upon incubation of only the recombinant protein and *in vitro* transcribed SNORD81, we conclude that the interaction is *direct*. This is supported by structural predictions of the MSC and SNORD81 using AlphaFold3^20^, indicating that SNORD81 directly binds to KARS (**Figure 5B,C**). Based on these predictions, two SNORD81 snoRNAs can bind to each MSC dimer, i.e. one per KARS monomer, resulting in up to four SNORD81 snoRNAs per MSC molecule, in which KARS is present in two homodimers^21^. The predicted binding sites are positioned within the N-terminal α-helix of KARS (aa 1-60) which is connected to the remaining part of KARS by a flexible linker region and lies exposed on the MSC surface. We next expressed N-terminal Flag-tagged KARS constructs in Kasumi-1 cells and performed anti-Flag RIPs. The constructs included KARS full-length/WT, KARS lacking the first 55 amino acids (ΔN55) and KARS with ten amino acids in the N-terminus replaced by alanine (10A), the latter representing *in silico* predicted KARS-SNORD81 interaction residues (**Figure 5D**, see also **Supplementary Figure 5A**). While western blot analysis showed sufficient and similar expression, as well as pulldown efficiency, no relevant SNORD81 was co-precipitated for wildtype or mutant KARS (**Supplementary Figure 5B,C**). RIPs using a KARS antibody, however, showed an enrichment over IgG for SNORD81, while the enrichment did not differ in cells with or without Flag-KARS-FL overexpression (**Supplementary Figure 5D**). We concluded that the N-terminal tag of KARS interfered with its RNA interaction properties, in line with *in silico* predictions and highlighting the importance of the N-terminal KARS region. In order to substantiate this hypothesis, we depleted Kasumi-1 cells of endogenous KARS using an sgRNA covering an exon-intron overlap (**Supplementary Figure 5E,F**), and conducted rescue experiments with untagged KARS. Only KARS full-length, but not KARS-ΔN55 or KARS-10A resulted in enhanced colony formation capacity (**Figure 5E, Supplementary Figure 5G)**.

**Figure 5.**
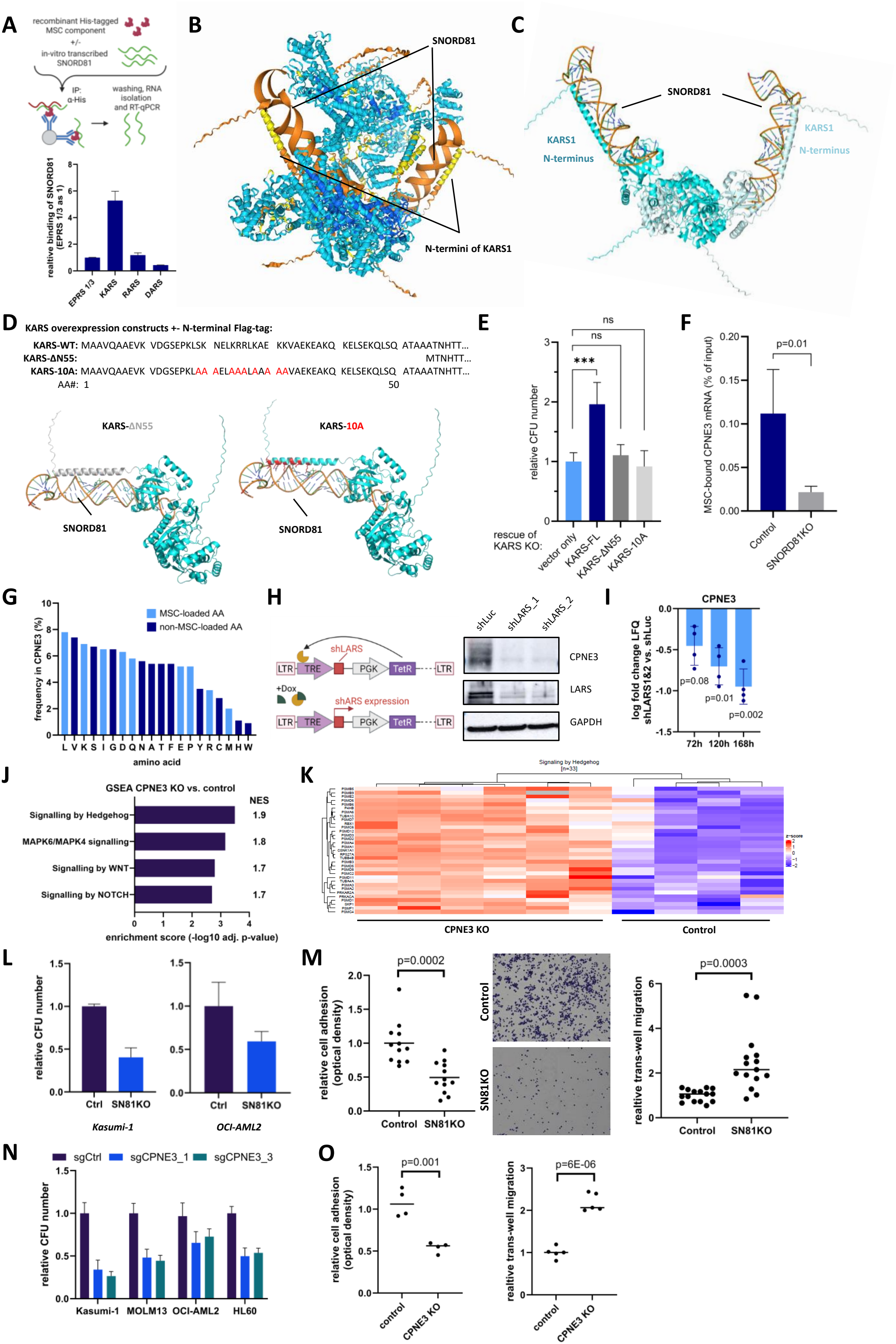
SNORD81 promotes CPNE3 translation by guiding its mRNA to the MSC and CPNE3 depletion mimics the phenotype of SNORD81 deletion in AML cells. A. *In vitro* pulldown assays with recombinant His-tagged MSC components and *in vitro* transcribed SNORD81 (scheme upper). MSC components were incubated with *in vitro* transcribed SNORD81. After anti-His IP, co-purified SNORD81 was analyzed by RT-qPCR. KARS efficiently bound SNORD81. Scheme created in BioRender. Rohde, C. (2027) https://BioRender.com/4js3qu6. B. AlphaFold3 based structure prediction of several MSC components (MARS, RARS, QARS, AIMP1, AIMP2, EEF1E1, 2x KARS) and two SNORD81 RNAs. C. AlphaFold3 based structure prediction of two KARS molecules and two SNORD81 molecules. SNORD81 binds to each KARS molecule at the N-terminal alpha-helix. D. Depiction of different KARS constructs, either with or without N-terminal Flag-tag, expressed in Kasumi-1 cells. E. Ectopic expression of KARS full-length, but not KARS-ΔN55 or KARS-10A can enhance colony formation capacity in KARS knockout cells. CFUs (n=3) of Kasumi-1 cells with co-transduction of sgKARS1_end (GFP) and different untagged KARS constructs (RFP). F. Analysis of CPNE3 mRNA binding to the MSC in the presence or absence of SNORD81. Interaction was analyzed by RIP-qPCR using LARS-antibodies in control and SNORD81 knockout cells. G. Amino acid composition of CPNE3. MSC- and non-MSC-loaded amino acids are labeled in different colors. Leucine is the most common amino acid in the CPNE3 protein sequence. H. Tetracycline-inducible shRNA-mediated depletion of LARS. Reduced expression of LARS and CPNE3 was assessed by western blot after tetracycline induction. Scheme created in BioRender. Rohde, C. (2027) https://BioRender.com/4js3qu6. I. Total proteomics was performed at different timepoint after tetracycline-inducible shRNA-mediated depletion of LARS. Depicted are log fold changes of CPNE3 LFQs between shLARS and shLuc (control) samples at different timepoints after induction. J. The impact of CPNE3 depletion was assessed by total proteome analysis. Shown is an excerpt of affected gene sets upon CPNE3 depletion. Signaling pathways with involvement in LSC homeostasis were significantly affected. K. The heatmap shows proteins of the Hedgehog signaling pathway affected by CPNE3 depletion in total proteome analysis. L. CFU assays in SNORD81 knockout and control cells, in Kasumi-1 and OCI-AML2 cell lines (n=3). M. Cell adhesion (fibronectin) assays with SNORD81 knockout and control cells (Kasumi-1, left and middle). Trans-well migration assays with SNORD81 knockout and control cells (Kasumi-1, right). N. CFU assays in different AML cell lines upon CPNE3 depletion by two different sgRNAs (n=3). Scramble sgRNA transduced cells served as control. O. CPNE3 depletion resulted in reduced cell adhesion (fibronectin assays, left) and enhanced migration (transwell migration assays, right) in MOLM13 leukemia cells (n=3).

We next analyzed whether deletion of SNORD81 would affect binding of CPNE3 mRNA to the MSC. RIP-qPCR for the MSC constituent LARS showed that the binding of CPNE3 mRNA to the MSC decreased upon SNORD81 depletion (**Figure 5F**). We conclude that SNORD81 binds to CPNE3 mRNA and guides it to the MSC, via the N-terminal region of KARS.

### Inducible LARS depletion results in reduced CPNE3 protein levels

Next, we assessed whether disruption of the MSC by depletion of an MSC component would affect CPNE3 protein levels. Stable knockout conditions could impede the assessment of MSC-specific effects on translation. Therefore, we chose a tetracycline-inducible shRNA-based knockdown system. Our proposed model posits that translation of snoRNA-guided mRNAs is fueled by local interaction with tRNA-loaded MSC. Leucine is the most abundant amino acid of CPNE3 (**Figure 5G**), hence we chose the MSC component LARS as shRNA target. Depletion of LARS resulted in reduced protein levels of CPNE3 (**Figure 5H**). In total proteome analyses, CPNE3 levels were downregulated upon LARS depletion in a time-dependent manner (**Figure 5I**). CPNE3 mRNA levels remained unaffected by LARS depletion (**Supplementary Figure 5H**).

### CPNE3 depletion reduced the clonogenic potential in AML and significantly affects typical LSC features and pathways

We next examined whether the functional effects of SNORD81 in AML are mediated through its downstream target, CPNE3 mRNA. CPNE3 is a calcium-dependent phospholipid-binding protein driving tumor cell migration in breast cancer^22^. In AML, two studies linked high CPNE3 levels with adverse prognosis^23,24^. In previously published protein expression data of primary AML leukemic stem cells (LSCs) versus non-LSCs^25^, CPNE3 was highly expressed in the LSC fraction in two out of three patients (**Supplementary Figure 5I**). To assess pathways with CPNE3 involvement we depleted CPNE3 in AML cell lines via CRISPR-Cas9 with two different sgRNAs and conducted total proteome analysis (**Supplementary Figure 5J**). Signaling pathways with known implications in LSC homeostasis ranked among the most affected gene sets, including Hedgehog, MAPK, WNT and NOTCH1 signaling (**Figure 5J,K**). This suggested that a substantial part of the functional implication of SNORD81 might indeed be mediated by its novel downstream target CPNE3. We therefore sought to compare phenotypic effects of both SNORD81 and CPNE3 depletion. Deletion of SNORD81 impaired colony formation capacity in AML cells (**Figure 5L**). SNORD81 depletion further resulted in reduced cell adhesion and enhanced migration of AML cells *in vitro* (**Figure 5M**). Both findings are in line with the dormant phenotype of LSCs with rather tight adhesion, similarly low migration and high SNORD81 expression. In line, CPNE3 depletion resulted in reduced clonogenic capacity of AML cells (**Figure 5N**). In trans-well migration and adhesion assays, CPNE3 depletion resembled the effects of SNORD81 knockout, resulting in reduced cell adhesion and enhanced transwell migration (**Figure 5O**). Taken together these data show that loss of either SNORD81 or its downstream effector CPNE3 share relevant effects of AML phenotypes.

### Hundreds of snoRNA-mRNA pairs bind to the multisynthetase complex

Finally, we aimed to identify MSC-bound snoRNA-mRNA pairs in a global manner. We performed chimeric eCLIPs targeting the KARS and DARS subunit of the MSC (**Figure 6A, Supplementary Figure 6A**). This resulted in the detection of more than 3.500 distinct snoRNA-mRNA pairs, of which 525 were detected with at least two different reads (**Figure 6B**). Notably, the vast majority of chimeras did not emerge from snoRNAs with their host gene (proximal) but consisted of snoRNAs and mRNAs encoded by different genes (distal and inter-chromosomal). Further analyses suggested that specific snoRNAs form hybrids with multiple different mRNAs. In particular, snoRNAs of the SNORD3/U3 loci exhibited multiple mRNA interactions (**Figure 6C**). Vice versa, several mRNAs were bound and therefore potentially regulated in their translation by different snoRNAs (**Figure 6D**). Particularly, mRNAs encoding mitochondrial proteins showed a larger number of snoRNA interactions. Consistent with regulation of identified chimera via the MSC, these mitochondrial proteins had a strong overrepresentation of leucine (loaded to tRNAs by the MSC component LARS) in their amino acid sequence (**Figure 6E**). Also on a global level, mRNAs detected in snoRNA-chimera contained a higher fraction of MSC-loaded amino acids in their encoded protein sequence (**Figure 6F**). Unfortunately, no SNORD81-CPNE3 chimeras were detected, likely due to limited sensitivity and a high number of false negatives. As further validation targets, we chose MSC-bound SNORD74 and SNORD79, which are encoded by the same host gene, i.e. GAS5 (**Figure 6G**). We generated knockout cells with deletion of the entire locus and conducted total proteome and transcriptome analyses. Two independent targets whose mRNAs formed part of a respective snoRNA-mRNA chimera (SNORD74 with RHOXF2 and KMT2D, SNORD79 with PTPN7 and TAOK3) were downregulated on the protein level upon knockout of these snoRNAs (**Figure 6H**). Consistent with an effect on the posttranscriptional level, the respective mRNA levels were not affected by the knockout (**Figure 6I**). Again, all four snoRNA-chimeric mRNAs showed a higher fraction of MSC-loaded amino acids in their encoded protein sequence (**Figure 6J**). As further validation we generated knockout cell lines with deletion of the SNORD74 locus alone. RHOXF2 emerged as one of the most significantly downregulated proteins in total proteome analyses (**Figure 6K**). KMT2D was not detected in this analysis. *In silico* analyses identified a close sequence overlap in antisense orientation between the respective snoRNA and mRNA pairs, including SNORD74 and the RHOXF2 mRNA (**Figure 6L, Supplementary Figure 6B-D**). Inducible depletion of the MSC component LARS resulted in significantly reduced RHOXF2 protein levels (**Figure 6M**). These findings further substantiate and characterize the novel mechanism of C/D box snoRNA binding to specific mRNAs and guiding them to the multisynthetase complex, thereby regulating translation in a snoRNA- and mRNA-specific manner (**Figure 6N**).

**Figure 6.**
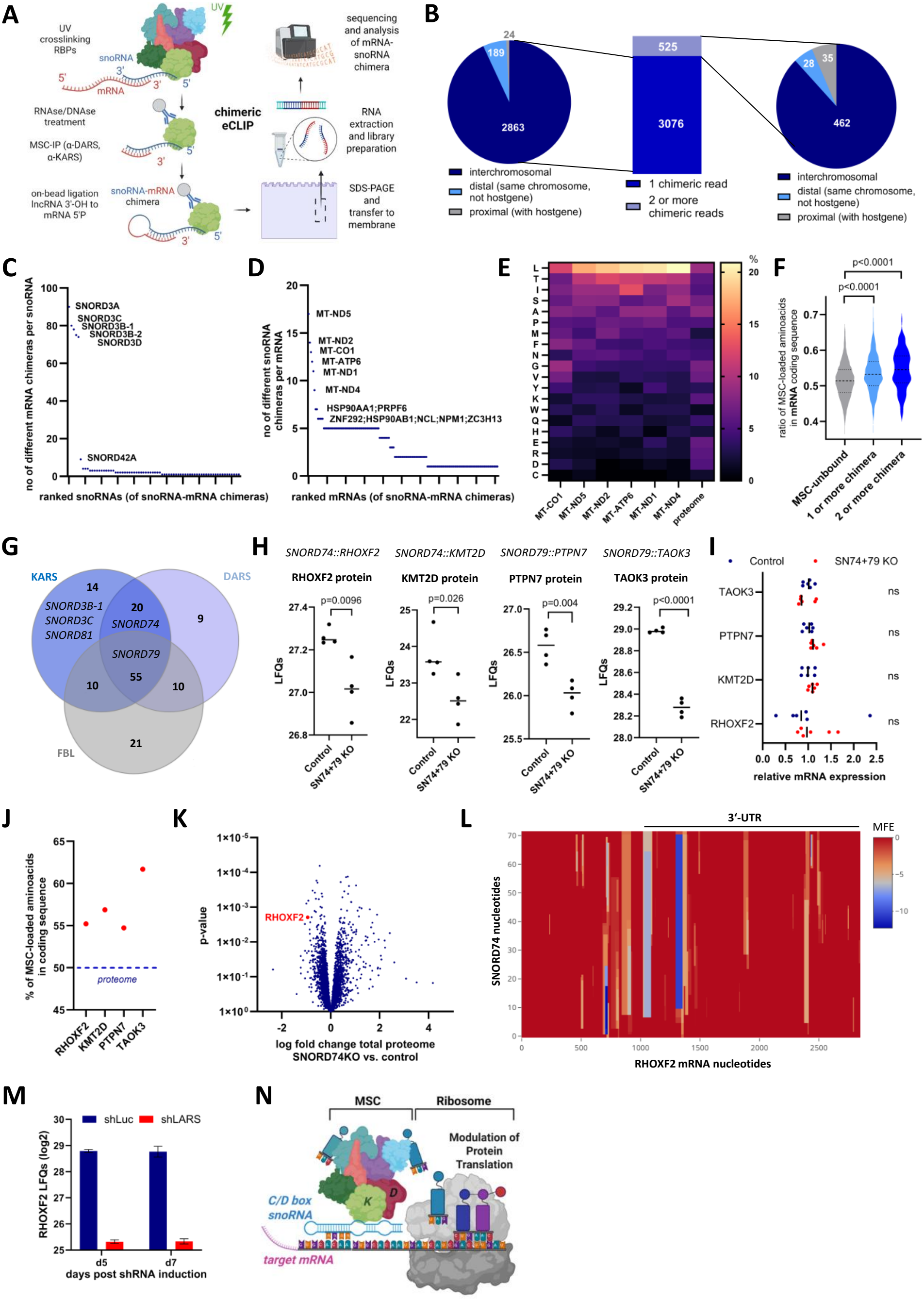
Systemic analysis of MSC-bound snoRNA-mRNA pairs by chimeric eCLIP. A. Schematic depiction of chimeric eCLIP using antibodies against KARS and DARS. Scheme created in BioRender. Rohde, C. (2027) https://BioRender.com/4js3qu6. B. Composition of chimeric snoRNA-mRNA reads: *interchromosomal* if snoRNA and mRNA loci of a chimera are on different chromosomes, *distal* if the loci lie on the same chromosome but the mRNA is not the host gene of the snoRNA, and *proximal* if the mRNA of the chimeric read is also the host gene of the snoRNA of the chimera. C. Chimeric eCLIP analysis. Chimeras with at least two reads were ranked based on the number of different mRNAs that form a chimera with the same snoRNA. D. Chimeric eCLIP analysis. Chimeras with at least two reads were ranked based on the number of different snoRNAs that form a chimera with the same mRNA. E. Amino acid composition of mitochondrial proteins with chimeric reads in chimeric eCLIP. Leucine (loaded on tRNA by the MSC-component LARS) is significantly overrepresented as compared to the frequency across all proteins. F. Amino acids whose tRNAs are loaded by the MSC were overrepresented among proteins encoded by mRNAs that form MSC-bound chimeras with snoRNAs. mRNAs with chimeras in the ceCLIP analyses were compared to the non-enriched mRNAs regarding the amino acid composition of their encoded proteins. G. Overlap of eCLIP data of KARS, DARS and FBL. Enrichment of specific snoRNAs in the different eCLIPs are highlighted. H. Protein levels of different SNORD74- and SNORD79-mRNA chimera targets in cells with knockout of both SNORD74/SNORD79, and control cells, assessed by total proteome analysis. I. The mRNA levels of different SNORD74- and SNORD79-mRNA chimera targets in cells with SNORD74/SNORD79 deletion, and control cells, assessed by total RNA sequencing. J. Amino acids whose tRNAs are loaded by the MSC were overrepresented in the protein sequence of RHOXF2, KMT2D, PTPN7 and TAOK3. The respective mRNAs were compared regarding the amino acid composition of their encoded proteins and compared to global proteome composition (UniProtKB/Swiss-Prot). K. Volcano blot of total proteome analysis in SNORD74 single-locus knockout versus control cells. RHOXF2 is highlighted. L. RNA-RNA interaction prediction by IntaRNA software between SNORD74 and RHOXF2 mRNA. RNA interaction probability based on minimum free energy (MFE). M. Total proteomics was performed at different timepoint after tetracycline-inducible shRNA-mediated depletion of LARS. Depicted are RHOXF2 LFQs in shLARS and shLuc (control) samples at different timepoints after induction. N. Schematic depiction: C/D box snoRNAs guide specific mRNAs and guide them to the multisynthetase complex, thereby regulating translation in a snoRNA- and mRNA-specific manner. Scheme created in BioRender. Rohde, C. (2027) https://BioRender.com/4js3qu6.

## Discussion

SnoRNAs are small non-coding RNAs that are highly expressed in many different cancer entities, their expression often inversely correlates with patient outcome and several individual C/D box snoRNAs have been established as oncogenic drivers^26–29^. While these effects are commonly thought to emerge from rRNA modifications, they cannot entirely be explained by their canonical function in ribosomal maturation and fidelity. It was previously suggested that snoRNAs can also modify mRNAs and thereby impact mRNA half-life and/or translation ^4,30,31^, a mechanism that also relies on the canonical formation of snoRNPs and 2’-O-methylation of target RNA in a sequence complementary manner. Only a very modest number of 2’-O-methylation sites has been reported in mRNA thus far, and snoRNA-independent mechanisms of mRNA 2’-O-methylation and consecutive translation regulation have been described, e.g. by the RNA methyltransferase FTSJ3^30,32^. Thus, additional roles of snoRNAs and their contribution to cancer biology have remained enigmatic.

In the current study we uncover that C/D box snoRNAs can regulate mRNA-specific translation in an entirely different way. We dissect this mechanism in the context of LSC homeostasis, specifically implicating SNORD81 and CPNE3 mRNA in the control of oncogenic parameters and providing data that the suggested mechanism operates more widely.

The involvement of the MSC in translation regulation has been discussed controversially over the past decades. Notably, translational functions of MSC subunits outside of the holo-complex have been reported. For instance, EPRS was shown to leave the MSC upon its phosphorylation, forming the GAIT complex (with RPL13a, SYNCRIP and GAPDH), which in turn binds to inflammatory mRNAs, such as VEGF-A, and blocks their translation^33^. An impact of the MSC *as a whole* on protein synthesis beyond providing loaded tRNA substrates has often been suspected, also given its interaction with translating ribosomes in *Thermococcus kodakarensis* or the fact that MSC-complexed RARS promotes protein synthesis more efficiently than free RARS^12,13^. Nevertheless, a recent study proposed that the primary function of the MSC is ex-translational^14^. This hypothesis was based on the finding that mammalian cells expressing a MSC lacking the ARSs QARS and RARS showed little or no difference in protein synthesis rates. In our study, we uncovered KARS to mediate the interaction with CPNE3 mRNA through SNORD81. Besides KARS we also found DARS to interact with numerous C/D box snoRNAs in our eCLIP analyses, whereas no relevant snoRNA binding was detected for LARS and EPRS. Therefore, the interaction with snoRNAs may be limited to specific MSC components. Neither QARS nor RARS were found to bind any mRNAs or snoRNAs tested by us in *in vitro* pulldown experiments. This could explain why loss of those MSC components had little effect on translation.

Our data indicate that the MSC regulates the translation of its targets in a snoRNA- and mRNA-specific manner. Given the number of MSC-bound snoRNAs, mRNAs and snoRNA-mRNA chimera identified in this study, this mechanism may impact translational regulation at an unexpected scale. It parallels other small RNA guided pathways, such as miRNA-mediated repression or CRISPR-guided targeting in terms of exploitation of the specificity of nucleic acid complementarity. Its remarkable elegance results from the physical coupling of specific mRNAs with the production site of aminoacylated tRNAs that their translation requires, spoon-feeding the translating ribosomes limiting building blocks. In doing so, it also constitutes a previously unrecognized function of snoRNAs in the cytoplasm for selective mRNA translation.

Analogously to strategies in the miRNA field, experimental and therapeutic approaches perturbing the snoRNA-mRNA or snoRNA-MSC interactions can be envisaged to be developed in the future.

Limitations of this study

The chimeric eCLIP approach likely suffers from a substantial number of false negatives. Hence, the list of snoRNA-mRNA chimeras makes no claim of completeness. Further, the identification of an MSC-bound snoRNA-mRNA chimera nominates the respective RNA pair for regulation via the MSC, but individual candidates require directed experimental validation. It will also be interesting to explore whether the MSC-snoRNA-mRNA system can be perturbed to control expression of specific genes without the need for genetic alteration.

## Supplementary Figure Legends

**Supplementary Figure 1.** A. Ribomethylation sequencing results from 88 primary AML specimens. Indicated are the average methylation levels (C-score) for each respective C/D box snoRNA target site, ranked by their variation across samples. The SNORD81 target site is marked by an asterisk.

B. CFU assays in CD34^+^ cells overexpressing SNORD81 or a control sequence (replicate #3).

C. Supplementary Figure to Figure 1E. Frequency of human CD45-positive (hCD45) cells was assessed by FACS at week 4 in peripheral blood.

**Supplementary Figure 2.**A. PNK assays using different RNAse concentrations and radioactive labeling of RNAs bound to DARS and LARS. RNAse concentration and membrane region that were cut out during eCLIP experiments is highlighted in red.

B. Number of bound RNAs identified in eCLIPs from Figure 2E. Depicted are pie diagrams of the RNA biotype distribution, as well as the absolute number of bound RNAs in each eCLIP.

C. Example read distributions at SNORD76 and SNORD81 loci are depicted for different eCLIPs.

**Supplementary Figure 3.** Different GO analyses from co-immunoprecipitation experiments in Figure 3C. For GO analysis only proteins bound in all three MSC-coIPs were taken into account.

**Supplementary Figure 4.**A. Schematic depiction of SNORD81 single-cell derived bi-allelic knockout generation (left). Validation of knockout on the DNA level by flanking PCR (right).

B. Schematic depiction of downstream analysis of SNORD81 knockout and control cells. Scheme created in BioRender. Rohde, C. (2027) https://BioRender.com/4js3qu6.

C. Volcano blot of RNA sequencing results in SNORD81 knockout versus control cells. CPNE3 is highlighted.

D. Overlap of significant hits in nascent proteome analysis upon SNORD81 depletion and RNAseq data upon the same conditions. CPNE3 is highlighted.

E. Volcano blot showing differential ribosome occupancy on mRNAs in ribosome profiling experiments in SNORD81 knockout versus control cells. CPNE3 is highlighted.

**Supplementary Figure 5.**A. Predicted KARS-SNORD81 interaction sites (RNA and protein) for both RNA-protein pairs (assuming one SNORD81 RNA binding to each KARS molecule of the KARS dimer), based on AlphaFold3.

B. Overexpression of different KARS constructs with or without N-terminal Flag-tag and RIPs using Flag- or KARS-antibodies (upper: scheme). Western blot showing equal expression and pulldown efficiency of N-terminally Flag-tagged KARS constructs in anti-Flag immunoprecipitation (lower). Scheme created in BioRender. Rohde, C. (2027) https://BioRender.com/4js3qu6.

C. Flag-RIP in Kasumi-1 cells with ectopic expression of N-terminally Flag-tagged KARS constructs. Depicted is SNORD81 RNA enrichment in Flag-RIP over IgG control. No relevant enrichment over IgG is observed.

D. Flag- and KARS-RIPs in Kasumi-1 cells with ectopic expression of N-terminally Flag-tagged KARS full-length/WT or empty vector. Depicted is SNORD81 RNA enrichment in Flag/KARS-RIP over IgG control. Only for RIPs of endogenous KARS a relevant enrichment of SNORD81 over IgG control is observed.

E. Knockout of endogenous KARS using an sgRNA with intron-exon overlap (sgKARS1_end). Upper: schematic depiction of sgRNA target region. Lower: western blot against KARS in control and knockout cells.

F. Depletion of KARS results in significantly reduced colony formation capacity. CFUs of Kasumi-1 cells transduced with control sgRNAs or an sgRNA targeting an exon-intron overlap and therefore specifically endogenous but not ectopically expressed KARS (sgKARS1_end).

G. Equal expression of ectopic untagged KARS constructs in KARS KO cells used for CFU assays (Figure 5E) was assessed by RT-qPCR with primers specific for ectopic KARS.

H. CPNE3 mRNA levels remain unaffected by inducible LARS depletion. CPNE3 mRNA levels (normalized to GAPDH mRNA) were assessed five days after shRNA induction by RT-qPCR.

I. In proteome analyses of LSCs versus non-LSCs (NPM/FLT3 WT, from Raffel et al. 2020) CPNE3 is significantly upregulated in two out of three patients.

J. Volcano blot of total proteome analysis results in CPNE3 knockout versus control cells. CPNE3 is highlighted.

**Supplementary Figure 6.**A. Gene ontology (GO) analysis of mRNAs identified in chimeras with at least two reads, containing or not containing proximal chimera, as well as comparison to GO analysis of mRNAs bound by KARS, DARS or FTSJ3 as control.

B. RNA-RNA interaction prediction by IntaRNA software between SNORD79 and TAOK3 mRNA. RNA interaction probability based on minimum free energy (MFE).

C. RNA-RNA interaction prediction by IntaRNA software between SNORD74 and KMT2D mRNA. RNA interaction probability based on minimum free energy (MFE).

D. IntaRNA-based complementary sequences between SNORD74 and RHOXF2 mRNA, SNORD79 and TAOK3 mRNA, and SNORD74 and KMT2D mRNA.

## Methods

### Cell culture and primary CD34^+^ cells

Kasumi-1 human AML cell lines were purchased from DSMZ and cultured in RPMI1640 (other cell lines) medium (21875091, Thermo Fisher Scientific, Waltham, Massachusetts, USA) supplemented with 20% FBS (FBS.S 0615, Bio&SELL GmbH, Feucht, Germany). HEK293T cells were cultured in IMDM supplemented with 10% FBS.

CD34^+^ hematopoietic stem and progenitor cells were cultured in IMDM (Thermo Fisher Scientific) supplemented with 20% BIT-9500, 50 ng/ml TPO, 100 ng/ml human SCF, 100 ng/ml human FLT3-Ligand, 35 nM UM171, 50 µg/ml gentamycin, 10^-4^ M b-mercaptoethanol and 10% penicillin-streptomycin.

### Isolation of primary CD34+ cells from healthy donors

Peripheral blood mononuclear cells were isolated using density gradient centrifugation using Miltenyi Biotec Ficoll-Paque (Miltenyi Biotec) and SepMate™-50 (IVD) Tubes (StemCell Technologies), according to the manufacturer’s instructions. For isolation of CD34^+^ cells residual erythrocytes were lysed with a 10x diluted Invitrogen™ eBioscience™ 10X RBC Lysis Buffer (Multi-species) (ThermoFisher). Afterwards, CD34^+^ cells were extracted using CD34 MicroBead Kit UltraPure, human (Miltenyi Biotec) and magnetic separation with MACS MS and LS columns (Miltenyi Biotec) on a Mini and MidiMACS Separator. Samples were only obtained from patients with informed consent. The ethics committee of Heidelberg University approved the study (S-686/2018).

### *In vivo* xenotransplantation assays

Human CD34+ hematopoietic stem and progenitor cells (HSPCs) from healthy donors were transduced with lentiviral constructs encoding SNORD81 or a control sequence, each co-expressing EGFP. Transduction efficiency was determined by flow cytometry prior to transplantation and ranged between 15–20%.

A total of 5 × 10^4^ viable CD34+ cells were injected intravenously into sublethally irradiated (2 Gy) NSG-3GS mice. Mice were randomly assigned to experimental groups (n = 6 per group). Peripheral blood samples were collected four weeks post-transplantation and analyzed by flow cytometry. Human engraftment was defined as the percentage of hCD45+ cells among total viable leukocytes. The fraction of transduced cells was determined as GFP+ within the hCD45+ compartment. To control for potential differences in transduction efficiency, both relative (GFP+ within hCD45+) and absolute engraftment levels (hCD45+ cells per µL blood) were evaluated. All animal experiments were conducted in accordance with institutional guidelines and approved by the relevant authorities (approval number G122/20).

### Generation of knockout cells

Plasmids encoding sgRNAs upstream and downstream of the respective snoRNA locus were generated by cloning the corresponding sequence into the pL-CRISPR.EFS.GFP vector (57818, Addgene, Watertown, Massachusetts, USA). Plasmids encoding sgRNAs targeting sequences upstream and downstream of the respective target were electroporated (Neon Transfection System, Thermo Fisher Scientific) at equal amounts into Kasumi-1 cells. 24-48h after electroporation GFP-positive cells were FACS-sorted as single cells into 96-well dishes. Grown single-cell derived clones were screened for biallelic target knockout on the DNA level by flanking PCRs and on the RNA level by RNA extraction and RT-qPCR. Equally treated single-cell clones but not harboring the deletion, as well as control sgRNA electroporated and sorted single-cell derived clones served as control.

For knockouts of coding RNAs, the respective sgRNA sequences were cloned into the pL-CRISPR.EFS.GFP vector (57818, Addgene, Watertown, Massachusetts, USA). Cell lines were then transduced by lentiviral transduction and FACS-sorted using GFP as marker. Lentivirus was produced according to standard procedures.

### Forced expression of SNORD81

Lentiviral vectors encoding SNORD81 fragments were generated by annealing pre-ordered forward and reverse oligonucleotides with the respective sequences and cloned into the pGreenPuro shRNA Cloning and Expression Lentivector (Cat. # SI505A-1, System Biosciences, LLC). Lentivirus was produced according to standard procedures.

### Forced expression of KARS constructs

Sequences for KARS and KARS-mutants were amplified out of cDNA using the respective primer pairs and by site-directed mutagenesis and subsequently cloned into pCDH-CMV-MCS-EF1-RFP vector (CD516B-2, System Biosciences, LLC). KARS and KARS-mutant constructs were cloned in two different ways, either containing an N-terminal Flag-tag or remaining untagged. Untagged constructs contained regions with silent mutations enabling qPCR detection of ectopically expressed KARS.

### RNA extraction, reverse transcription and quantitative PCR

RNA was isolated with Direct-zol RNA Miniprep (Biozol), RNeasy or miRNeasy miniprep (Qiagen) kits and transcribed into cDNA with random hexamers (N8080127, LIFE TECHNOLOGIES). Analysis was done by Real-time PCR (CFX96 Touch Real-Time PCR Detection System).

### Immunoblotting

Cells were pelleted and lysed and equal protein amounts were subjected to SDS PAGE and then transferred onto a nitrocellulose membrane.

### *In vitro* transcription of RNAs

Sequences for *in vitro* transcription were cloned into a plasmid with a T7 promoter. For transcription of small RNAs, i.e. SNORD81 and SNORA103, pre-ordered forward and reverse oligonucleotides with the respective sequences were annealed. Plasmids were linearized with restriction enzymes cutting behind the transcribed region of interest. RNAs were *in vitro* transcribed using the HiScribe T7 High Yield RNA Synthesis Kit (NEB). For transcription of biotinylated RNAs part of UTP was replaced by biot-UTP (Roche). Templates were digested by DNase I and RNA purified.

### *In vitro* pulldowns for analysis of snoRNA-protein interaction

Kasumi-1 cells were lysed in 20 mM Tris-HCl (pH 7.5), 100 mM KCl, 5 mM MgCl2, 0.5% Nonidet P-40, containing protease and RNase inhibitors. 500µg of lysate was incubated for 30min at RT with 1µg of *in vitro* transcribed biotinylated RNA and 250µl of 2x TENTN buffer (20 mM Tris-HCl (pH 8.0), 2 mM EDTA (pH 8.0), 600 mM NaCl, 1% (v/v) Triton X-100, 0.5% Nonidet P-40) at 500µl total volume supplemented with RNase inhibitors. rLys-C resistant streptavidin beads were generated as previously described^35^ and blocked overnight with salmon sperm and BSA. Lysates were precleared with beads before pulldowns for 30min. For captures, 50µl of beads was added to pre-cleared lysates for 30min at RT, shaking. Beads were washed 5 times with 1x TENTN buffer and co-purified proteins were analyzed by SDS-PAGE and western blotting or mass spectrometry analysis. For MS analysis reduction (DTT), alkylation (CAA) and digestion with rLys-C (Promega) digestion was performed on-bead for 4h at 37°C. Supernatants were then transferred to another tube, followed by digestion with trypsin overnight at 37°C. Following cleanup samples were analyzed on a Tri-Hybrid Orbitrap Fusion mass spectrometer (Thermo Fisher Scientific). Pulldowns with no RNA added (beads only), as well as pulldowns with the H/ACA-box snoRNA SNORA103 served as control. For evaluation of enrichment IBAQ ratios were used.

### Ribosome profiling

A final concentration of 100 μg/mL cycloheximide (CHX; cat. 4859, Sigma) were added to cell culture medium and incubated at 37°C for 10 minutes. Cells were collected and washed twice with PBS containing 100 μg/mL CHX. Afterward, cells were resuspended in lysis buffer [20 mmol/L Tris-HCl pH 7.4 (cat. AM9850G and cat. AM9855G, Thermo Scientific), 150 mmol/L NaCl (cat. AM9760G, Thermo Scientific), 5 mmol/L MgCl2 (cat. AM9530G, Thermo Scientific), 1 mmol/L dithiothreitol (DTT; cat. 43816, Sigma), 1% Triton X-100 (cat. T8787, Sigma), and 25 U/mL of Turbo DNase I (cat. AM2238, Thermo Fisher Scientific)] containing 100 μg/mL of CHX. Lysates were kept on ice for 10 minutes and further sheared by passing through a 26-G needle four times. Nuclei and debris were removed by centrifugation at 12,000 × g for 10 minutes. RNA concentration of the cell lysate was measured with a Qubit kit (Thermo Fisher Scientific). To generate ribosome-protected fragments (RPF), 20 μg of total RNA were diluted with polysome buffer (20 mmol/L Tris-Cl pH 7.4, 150 mmol/L NaCl, 5 mmol/L MgCl2, 1 mmol/L DTT, and 100 μg/mL of CHX) to 200 μL and treated with 7.5 μL of RNase I (100 U/μL, cat. AM2294, Invitrogen) for 45 minutes at room temperature with gentle mixing. Digestion was blocked by adding 10 μL of SUPERase·In RNase inhibitor. RPF was cleaned up with MicroSpin S-400 Columns (cat. GE27-5140-01, Sigma), followed by purification with the RNA Clean and Concentrator-25 kit (cat. R1017, Zymo Research).

RPF was loaded on 15% polyacrylamide TBE-urea gel (cat. EC6885BOX, Thermo Fisher Scientific) and RNA between 26 to 34 nucleotides was selected. End repair was performed with 10 U T4 PNK treatment (cat. M0201S, NEB) at 37°C for 1 hour. The libraries were prepared with NEBNext Small RNA Library Prep Set for Illumina and purified with AMPure beads (cat. 63881, Beckman Coulter), followed by high throughput sequencing on Illumina NextSeq 500.

### Co-immunoprecipitation

Immunoprecipitation of LARS, EPRS and AIMP3 was performed using Dynabeads® Protein G Immunoprecipitation Kit (Life Technologies, Darmstadt, Germany) according to manufacturer’s instructions. Precipitated proteins were eluted in Urea buffer 6 M for mass spectrometry analysis.

### Colony formation Assays

For cell lines, 300 cells were seeded into twelve-well plates with 600µl methylcellulose (04230, Stemcell technologies) supplemented with 1% penicillin streptomycin (A2213, Biochrom GmbH). For primary cells different amounts of cells (between 1000 and 4000) were seeded into 600µl methylcellulose (H4034, Stemcell technologies). After eight and ten days, colonies were counted. All experiments were performed with technical triplicates and each experiment was performed at least three times.

### Steady-state proteome analyses

Cell lines or primary cells were lysed in 50 mM ammonium bicarbonate containing 0.1% Rapigest (Waters) and sonicated samples were reduced with dithiothreitol, alkylated with chloroacetamide and digested with trypsin and rLysC (Promega). After acidification samples were spun and supernatants were used for injections.

A peptide amount corresponding to 1 μg was analyzed on a Tri-Hybrid Orbitrap Fusion mass spectrometer (Thermo Fisher Scientific) operated in data-dependent acquisition mode with HCD fragmentation.

RAW data were processed with MaxQuant (1.6.2.6) ^36^ using default settings. Only proteins with at least 1 unique peptide were considered as identified and normalized LFQ values were used for quantitative comparative analyses.

The gene set enrichment analyses (GSEA) were performed using R package fgsea (version 1.6.0) with a P-value ranking of proteins, gene sets defined by the REACTOME and HALLMARK pathway database.

### Nascent proteomics

Nascent proteomics studies were performed as described before^37^. Cells were pulse-labeled for 6 hours with AHA- and SILAC-amino acid containing medium. Compared conditions were labeled with different SILAC medium (HV or IM). After harvest, washing and cell lysis, equal amounts (750 μg each) from different conditions and SILAC labels ((HV)/(IM)) were combined and proceeded to AHA-enrichment. Newly synthesized proteins were enriched using the Click-iT® Protein Enrichment Kit (Invitrogen, Schwerte, Germany), applying the vendor’s protocol with slight modifications as described.

### RNA sequencing

RNAseq libraries were created following the manufacturer’s instructions for QuantSeq 3’ mRNA-Seq Library Prep Kit FWD for Illumina (type 015.96, Lexogen Inc), using 2 μg of RNA. Libraries were sequenced using an Illumina NextSeq 500 platform (EMBL Heidelberg). RNA sequencing data were analyzed using the QuantSeq Data Analysis Pipeline. The quality of sequences was evaluated using FastQC software (version 0.11.5) after adapter trimming with BBDUK software (version 35.92). Gene and transcript intensities were computed using STAR software (version 2.5.2a) with the Gencode Release 27 (GRCh38) human genome as a reference.

Total RNA differential expression analysis and normalization was conducted using DESeq2 (version 1.34.0) ^38^.

### RNA immunoprecipitation (RIP) and RIP-sequencing

Native RIP experiments were performed as previously described with slight alterations^39^. Immunoprecipitation and washing buffer salt concentrations were raised from 150mM to 250mM NaCl and the freezing step of lysates was not performed. Cell lysis was enhanced by mechanical lysis with a 25G syringe. For sequencing experiments libraries were prepared with a low-input protocol for polyadenylated RNAs and sequenced at a depth of 10-30 million reads per sample.

### *In vitro* pulldowns for RNA-RNA interactions

Kasumi-1 RNA was heated to 65°C for 3mins, then put on ice. 10µg of Kasumi-1 RNA was incubated for 1h at 37°C in hybridization buffer (400 mM NaCl, 50 mM TRIS pH 7.0, 1 mM EDTA, 10% formamide) with 1µg of biotinylated *in vitro* transcribed RNA and RNase inhibitor. NaOH treated streptavidin beads were added for 1h at 4°C, shaking. Beads were washed 5 times with washing buffer (5 mM Tris-HCl pH 7.5, 0.5 mM EDTA, 400 mM NaCl). RNA was isolated by Trizol addition and subsequent purification with the miRNeasy mini kit (Qiagen). Purified RNA was used for reverse transcription and qPCR analysis.

### Purification of recombinant MSC components

Coding sequences of MSC components were amplified from HL-60 cell line cDNA using respective primer pairs and cloned with a His-tag into pET-28a(+) expression vector. Protein expression was conducted in E.coli BL21 DE3 cells under IPTG induction at 20°C. Purification of MSC component proteins was performed using immobilized metal affinity chromatography (IMAC).

### *In vitro* pulldowns with recombinant MSC components

3µg of *in vitro* transcribed RNA were heated to 65°C for 2 minutes, put on ice for 2 minutes, supplied with RNA structure buffer (10 mM Tris pH 7, 0.1 M KCl, 10 mM MgCl2), and then shifted to room temperature (RT) for 20 minutes. *In vitro* transcribed RNA in the presence or absence of 10µg total Kasumi-1 RNA was incubated with 5µg of purified His-tagged MSC component in 500µl binding buffer (50 mM TrisCl 7.9, 10% Glycerol, 100 mM KCl, 5 mM MgCl2, 10mM β-ME, 0.1% NP-40, 1mM DTT, RNase inhibitor) and incubated at RT for 1h. Protein A/G magnetic beads were coupled with 5µg of His-antibody and after washing added to the reaction and incubated for 3h at 4°C, shaking. Beads were washed 6 times with NT-2 buffer (50mM Tris, 250mM NaCl, 1mM MgCl2, 0.1% NP40). RNA was isolated by Trizol addition and subsequent purification with the miRNeasy mini kit (Qiagen). Purified RNA was used for reverse transcription and qPCR analysis.

### eCLIP and chimeric eCLIP

eCLIP and chimeric eCLIP experiments were conducted according to published protocols with adaptations ^40,41^. Lysis and washing buffer conditions as well as RNase A and I concentrations were titrated in PNK assays. PNK assays were performed as previously described ^42^. Crosslinked samples were treated with DNase I and increasing concentrations of RNAse I or A for partial RNA digestion. Following target-protein IP and washing co-purified RNA was radiolabeled with γ-32P-ATP (Hartmann Analytic) and subjected to SDS-PAGE and blotting on a nitrocellulose membrane. Radiolabeled RNA was visualized on a HyperfilmTM (Cytiva) and target protein by western blotting.

For final experiments we used lysis buffer with a salt concentration of 300mM NaCl. 2µg of antibody and 25µl of protein A/G magnetic beads (Bio-Rad) were used per IP. Partial RNA digestion was performed for at 0.5ng/µl RNase A (KARS, EPRS, FBL, FTSJ3) and 0.1ng/µl RNase A (DARS, LARS) final concentration at 37°C for 15min.

Library generation was performed according to original protocol and libraries were sequenced at a depth of 50M reads per sample for eCLIP and 100M reads per sample for chimeric eCLIP experiments. Experiments were conducted in biological triplicates for eCLIP and biological duplicates for chimeric eCLIP experiments.

### Bioinformatics

Further bioinformatical analyses were performed using R version 4.4.1. Structural predictions were performed using AlphaFold3 software^20^. Amino acid composition of the entire protein was calculated based on release notes for UniProtKB/Swiss-Prot release 2013_04 - April 2013 from the Expasy server ^43^.

### Statistical analysis

Statistical tests for bar charts and growth assays were perfomed using R version 4.5 and R-studio version 1.13 or graph pad prism version 9.3.1. Values in bar charts and growth assays are presented as mean ± s.d. of replicates. Two-tailed Student’s test was used to determine statistical significance for bar charts and growth charts unless stated otherwise.

### RNA-RNA interaction *in silico* prediction

For *in silico* prediction of RNA-RNA interactions we used the IntaRNA 2.0 package locally installed^19^.

## Data availability

Primary AML and healthy samples ribomethylation data have previously been published and are deposited in the Gene Expression Omnibus (GEO) under accession code GSE184727^2^. The small RNA sequencing data from primary AML specimens with low, medium or high LSC frequency have previously been published and are deposited in the Gene Expression Omnibus (GEO) under accession code GSE95721^16,34^. All other data supporting the findings of this study are available from the corresponding author on request.

## Graphical outlines

Workflow schemes were created with BioRender.com.

## Acknowledgments

This work was funded by the German Research Foundation project number 533056198 SFB 1709.

The authors gratefully acknowledge the data storage service SDS@hd supported by the Ministry of Science, Research and the Arts Baden-Württemberg and the German Research Foundation through grant INST 35/1503-1 FUGG.

We thank Stefanie Hofmann from FACS core facility of the Heidelberg University hospital for cell sorting.

Dr. Maximilian Felix Blank and Dr. Cornelius Pauli have been funded by a fellowship of the DKFZ Clinician Scientist Program, supported by the Dieter Morszeck Foundation.

## Authorship

M.F.B. designed the research, performed the research, analyzed and interpreted the data and wrote the manuscript; C.R. analyzed and interpreted the data; D.H. performed research, analyzed and interpreted the data; V.S., S.M.N.Z., C.A., F.Z., and D.G. performed research; M.S. performed *in vivo* experiments; C.P., A.A.S., L.W., S.F., and Y.L. contributed to analyzing and interpreting the data. J.L., M.F. and M.W.H. contributed to interpreting the data and writing the manuscript; J.K. contributed to designing the research, interpreting the data and writing the manuscript; and C.M.T supervised and designed the research, analyzed and interpreted the data, and wrote the manuscript.

