## Supplementary Figures for "SnoRNAs guide mRNA-specific translation via the multisynthetase complex"

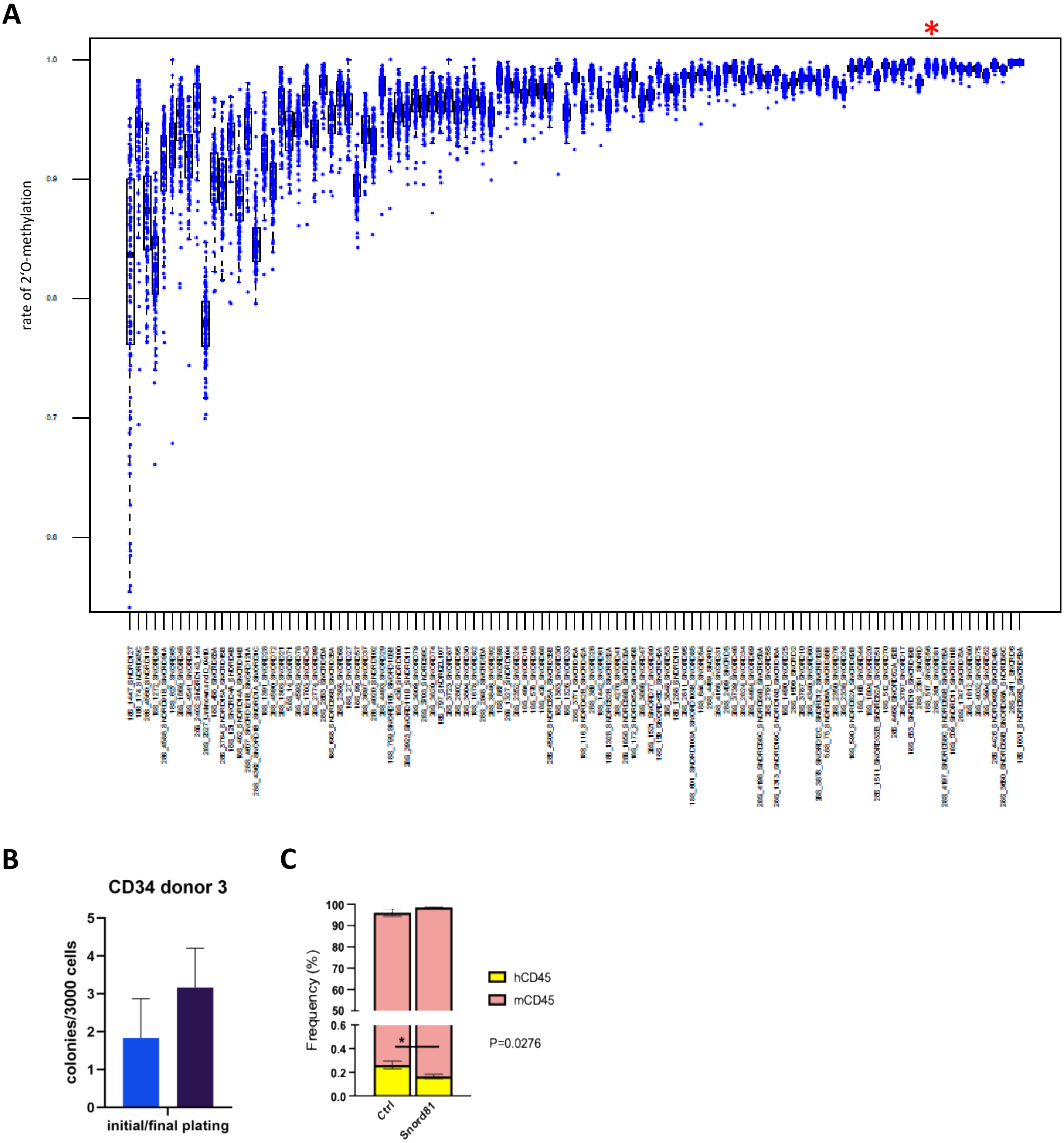



**Supplementary Figure 1.**

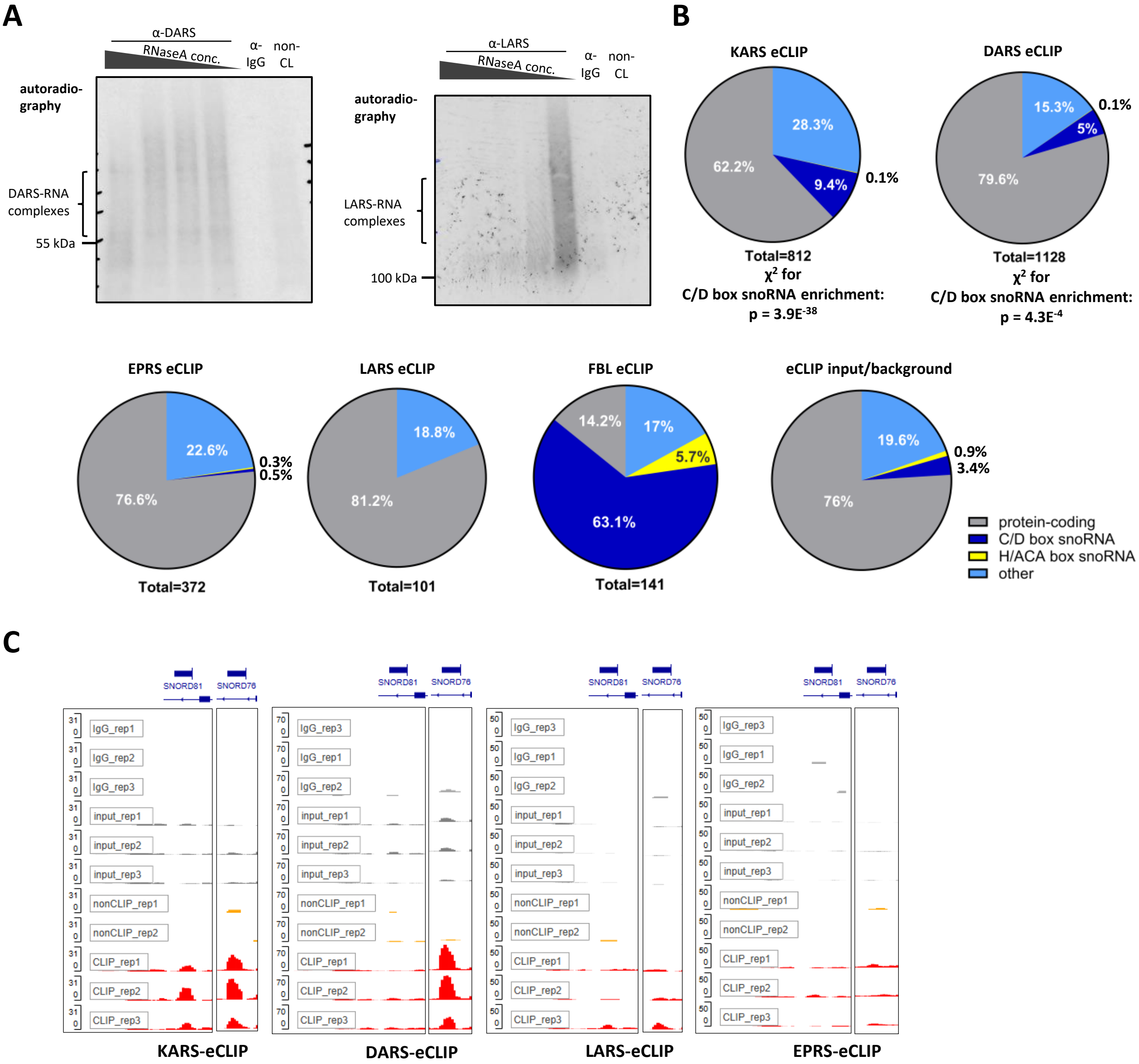


**Supplementary Figure 2.**

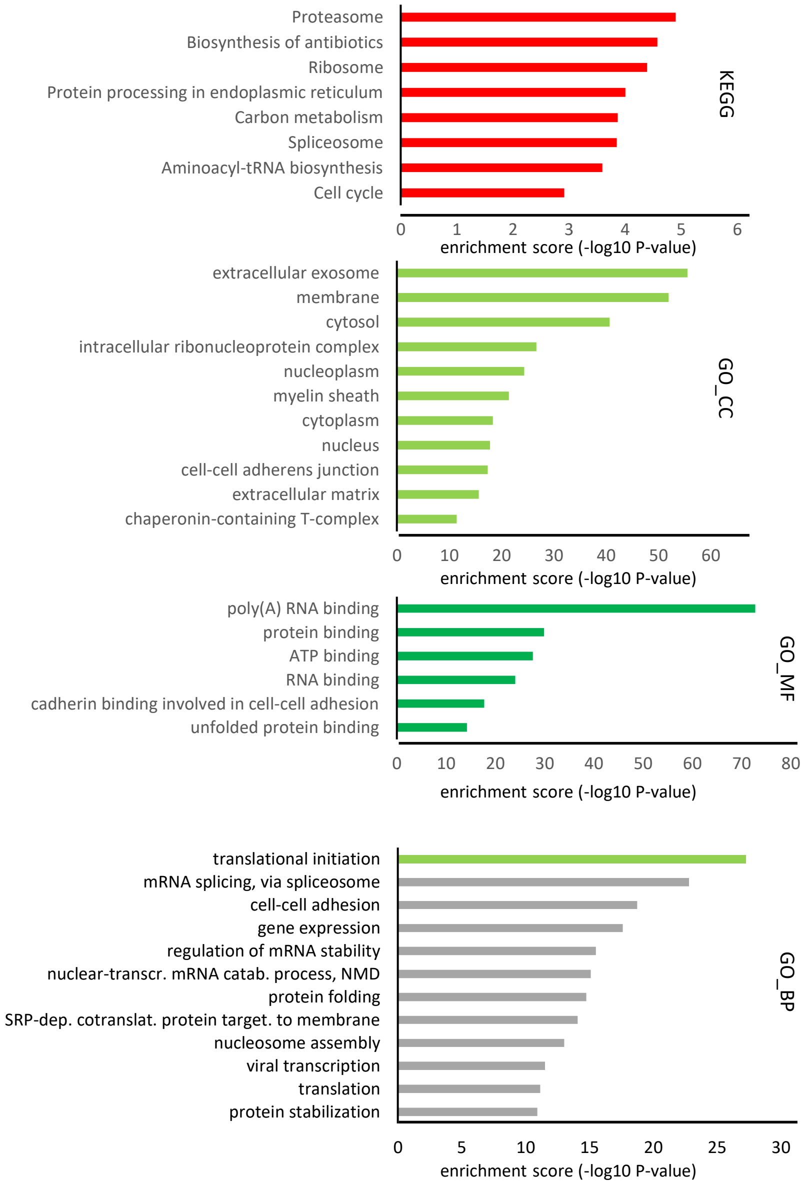


**Supplementary Figure 3.**

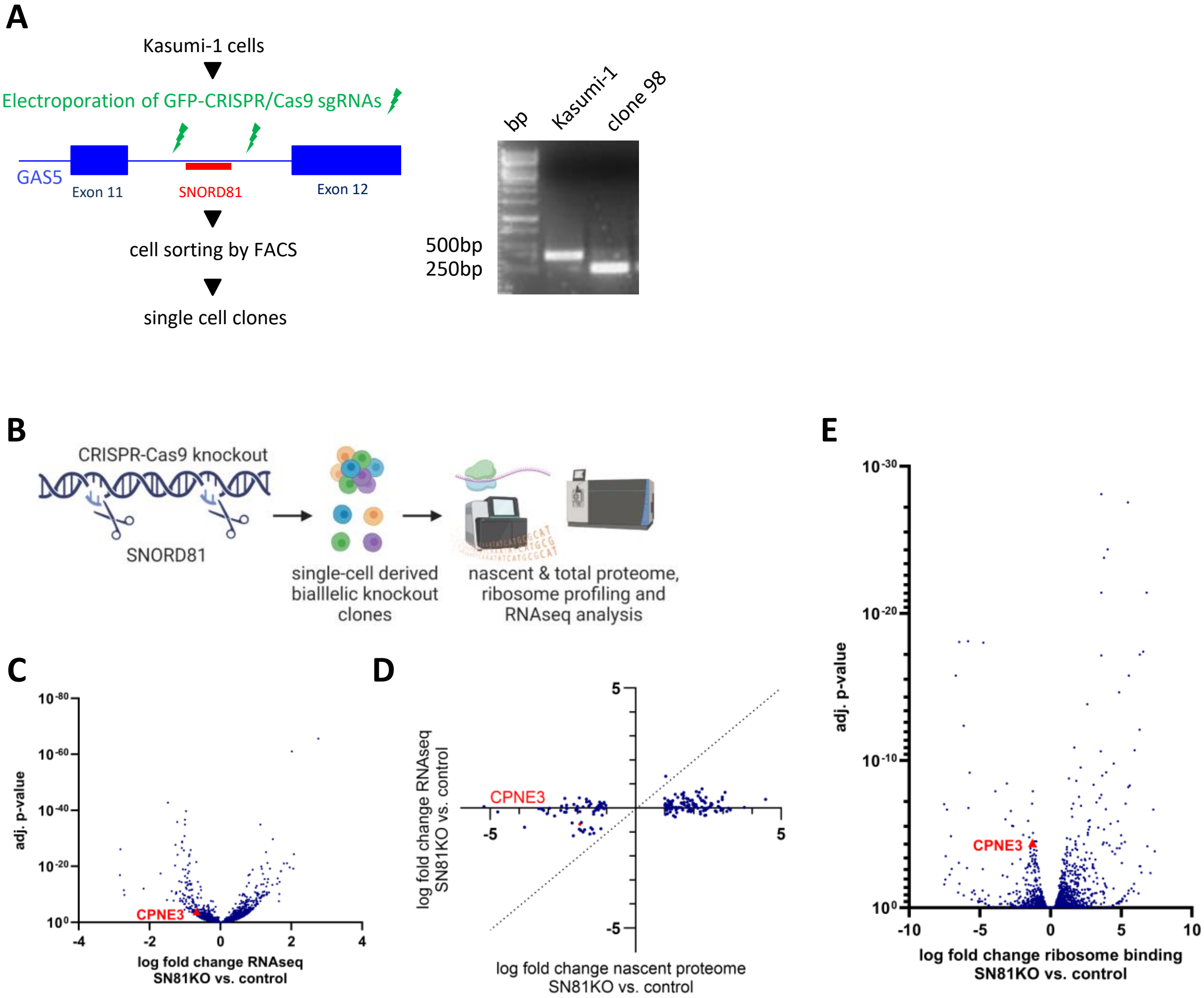


**Supplementary Figure 4.**

**A**

**Predicted KARS1-SNORD81 interaction sites (KARS1 dimer with two SNORD81 RNAs):**

**KARS1 molecule 1**

```
Interface: 28  residues
Sequence :    1  MAAVQAAEVK VDGSEPKLSK NELKRRLKAE KKVAEKEAKQ KELSEKQLSQ  51
Interface:    1  ---------- ---------- *---*--*-- ***-**--*- --*--*---*  51
Sequence :   51  ATAAATNHTT DNGVGPEEES VDPNQYYKIR SQAIHQLKVN GEDPYPHKFH  101
Interface:   51  ---------- ---------- ---------- ---------- ----------  101
Sequence :  101  VDISLTDFIQ KYSHLQPGDH LTDITLKVAG RIHAKRASGG KLIFYDLRGE  151
Interface:  101  ---------- ---------- ---------- -----****- **-*------  151
Sequence :  151  GVKLQVMANS RNYKSEEEFI HINNKLRRGD IIGVQGNPGK TKKGELSIIP  201
Interface:  151  --*-*---*- *--------- ---------- ---------- *****-----  201
Sequence :  201  YEITLLSPCL HMLPHLHFGL KDKETRYRQR YLDLILNDFV RQKFIIRSKI  251
Interface:  201  ---------- ---------- ---------- ---------- ----------  251
Sequence :  251  ITYIRSFLDE LGFLEIETPM MNIIPGGAVA KPFITYHNEL DMNLYMRIAP  301
Interface:  251  ---------- ---------- ---------- ---------- ----------  301
Sequence :  301  ELYHKMLVVG GIDRVYEIGR QFRNEGIDLT HNPEFTTCEF YMAYADYHDL  351
Interface:  301  ---------- ---------- ---------- ---------- ----------  351
Sequence :  351  MEITEKMVSG MVKHITGSYK VTYHPDGPEG QAYDVDFTPP FRRINMVEEL  401
Interface:  351  ---------- ---------- ---------- ---------- ----------  401
Sequence :  401  EKALGMKLPE TNLFETEETR KILDDICVAK AVECPPPRTT ARLLDKLVGE  451
Interface:  401  ---------- ---------- ---------- ---------- ----------  451
Sequence :  451  FLEVTCINPT FICDHPQIMS PLAKWHRSKE GLTERFELFV MKKEICNAYT  501
Interface:  451  ---------- ---------- ---------- ---------- ----------  501
Sequence :  501  ELNDPMRQRQ LFEEQAKAKA AGDDEAMFID ENFCTALEYG LPPTAGWGMG  551
Interface:  501  ---------- ---------- ---------- ---------- ----------  551
Sequence :  551  IDRVAMFLTD SNNIKEVLLF PAMKPEDKKE NVATTDTLES TTVGTSV  597
Interface:  551  ---------- ---------- ---------- ---------- -------  597
```

**SNORD81 molecule 1**

```
Interface: 21  residues
Sequence :    1  CAGAAUACAU GAUGAUCUCA AUCCAACUUG AACUCUCUCA CUGAUUACUU  51
Interface:    1  ------**-- *-------- ****------ ---*****-- ------**** *  51
Sequence :   51  GAUGACAAUA AAAUAUCUGA UAUUCUG  77
Interface:   51  ---------- ****------ -------  77
```

**KARS1 molecule 2**

```
Interface: 35  residues
Sequence :    1  MAAVQAAEVK VDGSEPKLSK NELKRRLKAE KKVAEKEAKQ KELSEKQLSQ  51
Interface:    1  ---------- --------** **----- ******-*-- -*---*--*- ---  51
Sequence :   51  ATAAATNHTT DNGVGPEEES VDPNQYYKIR SQAIHQLKVN GEDPYPHKFH  101
Interface:   51  ---------- ---------- ---------- ---------- ----------  101
Sequence :  101  VDISLTDFIQ KYSHLQPGDH LTDITLKVAG RIHAKRASGG KLIFYDLRGE  151
Interface:  101  ---------- ------**** ---------- -----***** -*-*------  151
Sequence :  151  GVKLQVMANS RNYKSEEEFI HINNKLRRGD IIGVQGNPGK TKKGELSIIP  201
Interface:  151  --*-*-*--- *--------- ---------- ---------* *****-----  201
Sequence :  201  YEITLLSPCL HMLPHLHFGL KDKETRYRQR YLDLILNDFV RQKFIIRSKI  251
Interface:  201  ---------- ---------- ---------- ---------- ----------  251
Sequence :  251  ITYIRSFLDE LGFLEIETPM MNIIPGGAVA KPFITYHNEL DMNLYMRIAP  301
Interface:  251  ---------- ---------- ---------- ---------- ----------  301
Sequence :  301  ELYHKMLVVG GIDRVYEIGR QFRNEGIDLT HNPEFTTCEF YMAYADYHDL  351
Interface:  301  ---------- ---------- ---------- ---------- ----------  351
Sequence :  351  MEITEKMVSG MVKHITGSYK VTYHPDGPEG QAYDVDFTPP FRRINMVEEL  401
Interface:  351  ---------- ---------- ---------- ---------- ----------  401
Sequence :  401  EKALGMKLPE TNLFETEETR KILDDICVAK AVECPPPRTT ARLLDKLVGE  451
Interface:  401  ---------- ---------- ---------- ---------- ----------  451
Sequence :  451  FLEVTCINPT FICDHPQIMS PLAKWHRSKE GLTERFELFV MKKEICNAYT  501
Interface:  451  ---------- ---------- ---------- ---------- ----------  501
Sequence :  501  ELNDPMRQRQ LFEEQAKAKA AGDDEAMFID ENFCTALEYG LPPTAGWGMG  551
Interface:  501  ---------- ---------- ---------- ---------- ----------  551
Sequence :  551  IDRVAMFLTD SNNIKEVLLF PAMKPEDKKE NVATTDTLES TTVGTSV  597
Interface:  551  ---------- ---------- ---------- ---------- -------  597
```

**SNORD81 molecule 2**

```
Interface: 24  residues
Sequence :    1  CAGAAUACAU GAUGAUCUCA AUCCAACUUG AACUCUCUCA CUGAUUACUU  51
Interface:    1  ------**- ***------- ***------- ---*****-- -----***** *  51
Sequence :   51  GAUGACAAUA AAAUAUCUGA UAUUCUG  77
Interface:   51  ---------- *****----- -------  77
```

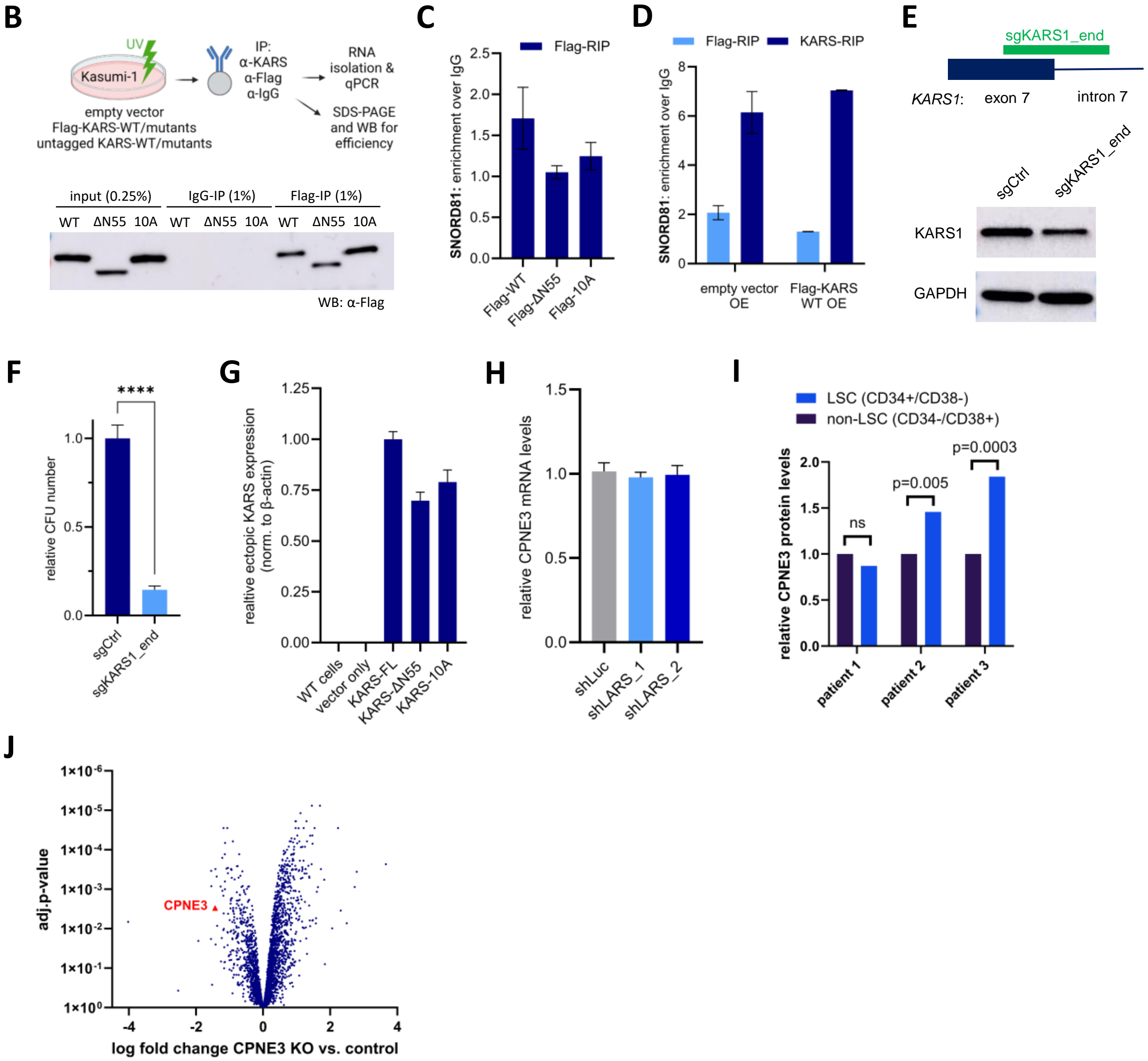



**Supplementary Figure 5.**

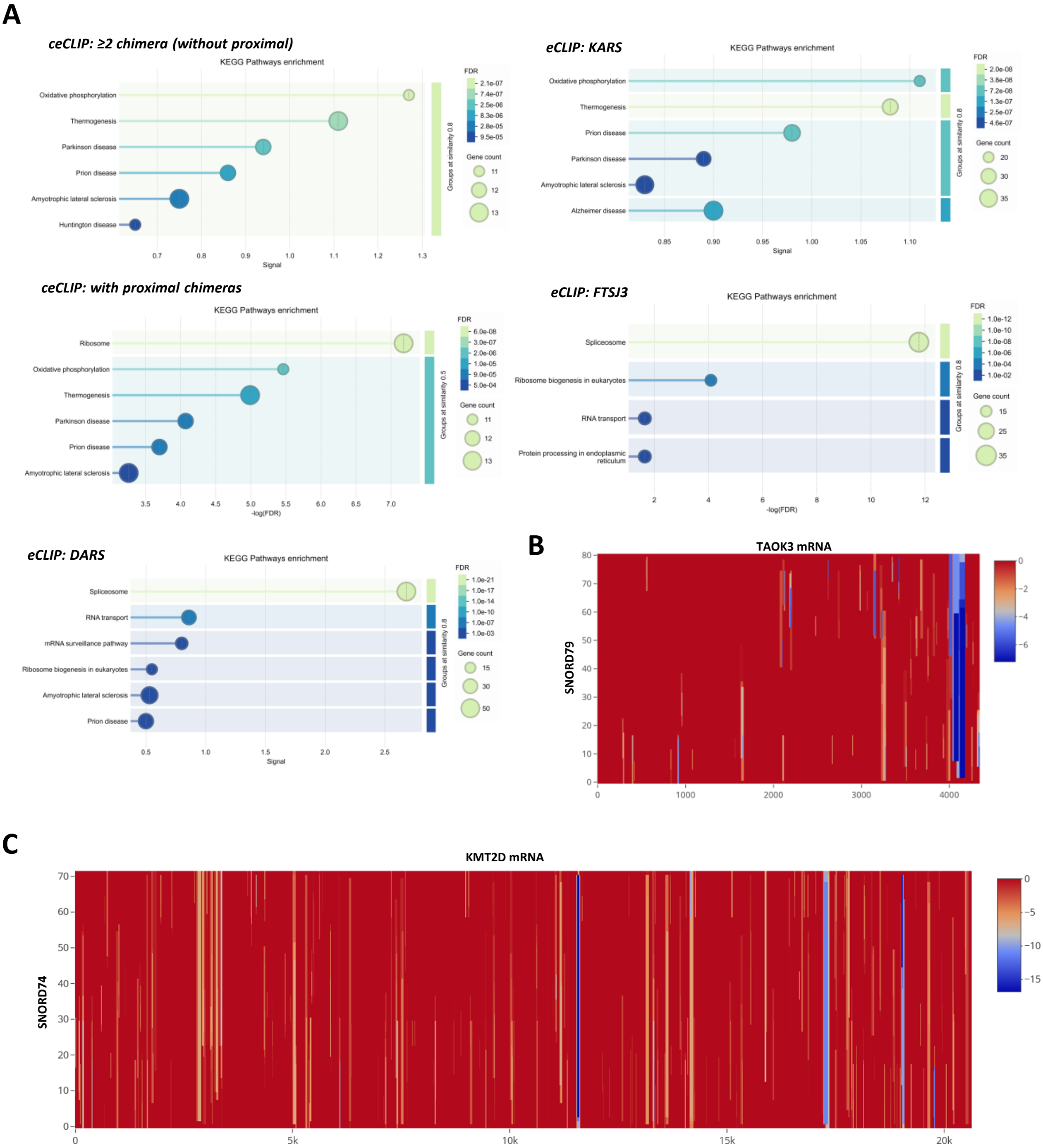


**D**

*SNORD74 & RHOXF2*

```
          1294                                                           1349
             |                                                           |
5'-GGA...GAGU       U   -  C  U    G   -  GA   U  CC    G  ---  UGG       ACAC...G
GA-3'
             CACCAUC GGG GG UG GCAU UCA CA  AUU UC  AUGU CC   CA   CAGGCUU
             +++++++ |:| || || |||| ||| ||  |:| ||  |||| ||   ||   +++++++
             GUGGUAG CUC CC AC CGUA AGU GU  UGA AG  UACA GG   GU   GUCCGAA
         3'-G       U   G  A  -    -   A  AA   C  UC    G  AUG  UGU       GUAG...G
UC-5'
             |                                                           |
            71                                                           13
query
interaction energy = -10.43 kcal/mol
```

*SNORD79 & TAOK3*

```
          4122                                                              4177
             |                                                              |
5'-AGG...CUUU      CUUCCC   C  A  ------        -  -    CA    UAUUG       C  ACUU.
..ACA-3'
             AUCUCC      CUU CU AG      UCCCAUUU CU UGGU  UAAA     CAUUAUU AC
             ||||||      ||| || ||      |+++++++ || |::|  ||||     +++++++ ||
             UAGAGG      GAA GA UC      AGGGUAGA GA AUUA  AUUU     GUAGUGA UG
3'-GAC...UAAU      UAAAA-   A  G  UCCCUA        C  A    AA    UA---       U  UC-5'
             |                                                              |
            62                                                              3
query
interaction energy = -7.21 kcal/mol
```

*SNORD74 & KMT2D*

```
         11545                                                                       11612
             |                                                                       |
5'-GCC...AGGG  G           CACC      GAA-  G-  AGCA  -             CCAG    -  -       GACC...AUA-3'
             CA CAUUGGGGUGG    UGGUAU    CA  AC    AG UGUCUCUGCUAGC    AGGC UC UCGGGGG
             || |||::|:|:||    |||:||    ||  ||    || ||||:||:|:|:|    |||| || +++++++
             GU GUAGUCUCGCC    ACCGUA    GU  UG    UC ACAGGGAUGGUUG    UCCG AG AGUCUCC
         3'-G  G           A---      AGUA  AA  ACAG  U             UG--    A  U       GUC-5'
             |                                                                       |
            71                                                                       4
query
interaction energy = -16.82 kcal/mol
```

**Supplementary Figure 6.**
